# A genome-scale *cis*-regulatory atlas of human endoderm development

**DOI:** 10.64898/2026.12.07.772082

**Authors:** Renhe Luo, Berk Turhan, Yunxiao Yang, Denis Torre, Xianming Wang, Nan Hu, Tabassum Fabiha, Jielin Yan, Hyein Cho, Karthik Guruvayurappan, Aaron Zhong, Thomas Vierbuchen, Lorenz Studer, Ting Zhou, Kushal K. Dey, Michael A. Beer, Danwei Huangfu

**Affiliations:** Developmental Biology Program, Sloan Kettering Institute, New York City, NY, USA; Louis V. Gerstner Jr. Graduate School of Biomedical Sciences, Memorial Sloan Kettering Cancer Center, New York City, NY, USA; Computational and Systems Biology Program, Memorial Sloan Kettering Cancer Center, New York City, NY, USA; Weill Cornell Graduate School of Medical Sciences, Weill Cornell Medical College, 1300 York Avenue, New York City, NY, USA; Department of Biomedical Engineering and McKusick-Nathans Department of Genetic Medicine, Johns Hopkins University, Baltimore, MD, USA; The SKI Stem Cell Research Facility, Sloan Kettering Institute, Memorial Sloan Kettering Cancer Center, New York City, NY, USA; The Center for Stem Cell Biology, Sloan-Kettering Institute for Cancer Research, New York City, NY, USA

**Author notes:** Correspondence author. Email: Kushal Dey, Michael Beer, Danwei Huangfu. These authors contributed equally: Renhe Luo, Berk Turhan, Yunxiao Yang, and Denis Torre.

## Abstract

Reconstructing gene regulatory networks during human development requires identifying functional *cis*-regulatory elements (CREs) and their target genes, yet current large-scale regulatory maps derive largely from steady-state cell lines and miss dynamic interactions that emerge during developmental transitions. Here, we establish a *cis*-regulatory atlas of human definitive endoderm differentiation by integrating the largest CRE CRISPRi Perturb-seq screen to date in a human developmental system with single-cell multiomics, natural genetic variation, and predictive modeling. Perturbation of more than 10,000 candidate CREs identified 1,770 *cis*-element-to-gene (*cis*-E2G) links, compared with 471 in the current ENCODE CRISPR benchmark aggregated from multiple studies in a cancer cell line (K562). Expression quantitative trait locus mapping in a village of 44 genetically diverse human pluripotent stem cell lines provided independent genetic support for these links. We developed egNexus, trained on these perturbation data, which predicted more than 20,000 *cis*-E2G links and outperformed scE2G and AlphaGenome, particularly for distal interactions, highlighting the importance of context-matched training data, particularly perturbation data. Finally, we developed CRISProg to link CRE perturbations through their target genes to downstream developmental programs. This study provides a foundation for reconstructing developmental regulatory networks, interpreting noncoding variation, and training AI models of gene regulation.

## Introduction

The regulatory architecture of human development is shaped by dynamic enhancer activity^1–6^, long-range regulatory interactions^7–11^, and context-dependent relationships between *cis*-regulatory elements (CREs) and their target genes^12–20^. However, existing regulatory maps, including large-scale resources such as ENCODE^9,21^, predominantly characterize established cell lines and steady-state cellular contexts, likely missing regulatory interactions that emerge during developmental transitions. Consistent with this, many disease-associated noncoding variants are not explained by regulatory effects measured in adult tissues^22,23^, and some genetic effects on gene expression emerge only during differentiation^1,24^. We recently identified a distal enhancer active during pancreatic differentiation from human pluripotent stem cells (hPSCs) that harbors a fine mapped type 2 diabetes (T2D) risk variant and regulates *ONECUT1* approximately 664 Kb away, an interaction missed by previous genetic studies, which assigned the variant to the nearest gene, *WDR72*^7^. Such findings highlight that interpreting noncoding genetic variation requires identifying functional regulatory elements and their target genes in relevant developmental contexts.

Building regulatory maps that assign CREs to their target genes requires integrating complementary approaches, each with distinct limitations. CRISPR-based enhancer perturbation screens provide direct experimental evidence linking CREs to their target genes^1,7,25–29^, but remain limited in scale and cellular context: the current ENCODE CRISPR benchmark comprises 471 positive links aggregated from multiple studies in a single cancer cell line, K562^21,30^. Massively parallel reporter assays measure the regulatory potential of hundreds of thousands of sequences in parallel, yet test them outside their native chromatin context and do not assign elements to endogenous target genes^19,31,32^. eQTL mapping captures the effects of natural genetic variation, and pooled hPSC ‘village’ designs now enable such mapping across genetically diverse lines under controlled differentiation conditions^33–35^, although its resolution remains limited by linkage disequilibrium and statistical power^36,37^. Bulk epigenomic profiling, including ATAC-seq and histone ChIP-seq, nominates candidate CREs^9^, and 3D contact maps suggest their potential targets^38,39^, but chromatin activity and physical proximity alone do not establish regulatory function^19,40,41^. Computational models can integrate these data to predict functional enhancer–gene links genome-wide, including in cell types without direct perturbation data^13,19^. Single-cell multiome profiling, now broadly applied across cell and tissue types and resolving the cell-type heterogeneity of bulk assays, enables prediction from paired chromatin accessibility and gene expression, either through statistical association^42–46^ or, in the case of scE2G, through supervised training on CRISPR perturbation data^47^; however, accuracy depends on the cellular context of that training data, and scE2G, like ENCODE-rE2G, is trained on the K562 benchmark^21^. Sequence-based models, including AlphaGenome, still underestimate distal enhancer effects^48–51^. Whether these models capture regulatory interactions during developmental transitions remains largely untested.

Here, we address these gaps using a tractable hPSC-derived definitive endoderm (DE) developmental system^1,52,53^ to establish a *cis*-regulatory atlas that integrates a genome-scale CRE CRISPRi Perturb-seq screen, single-cell multiomics, and eQTL mapping in a genetically diverse hPSC village (**Fig. 1**). Using these complementary data modalities, we develop three interconnected analytical approaches: chromatin-loop-informed identification of functional *cis*-regulatory interactions from enhancer perturbations; egNexus, a genome-scale predictive *cis*-element-to-gene (*cis*-E2G) framework trained on experimentally identified *cis*-E2G links using multiome and developmental chromatin features; and CRISProg, which connects CRE perturbations through their experimentally identified *cis*-targets to downstream developmental gene programs. CRISPRi Perturb-seq targeting more than 10,000 candidate CREs identified 1,770 experimentally supported *cis*-E2G links, and eQTL mapping across 44 hPSC lines provided independent genetic support for these interactions. egNexus generated more than 20,000 high-confidence *cis*-E2G predictions and substantially outperformed existing methods, scE2G and AlphaGenome, particularly for distal interactions. Finally, CRISProg identified key regulators of gene programs characterizing different endoderm differentiation stages. Together, our study establishes an experimentally grounded framework for reconstructing developmental regulatory networks and generating high-quality datasets for training and benchmarking AI models for regulatory prediction.

**Figure 1.**
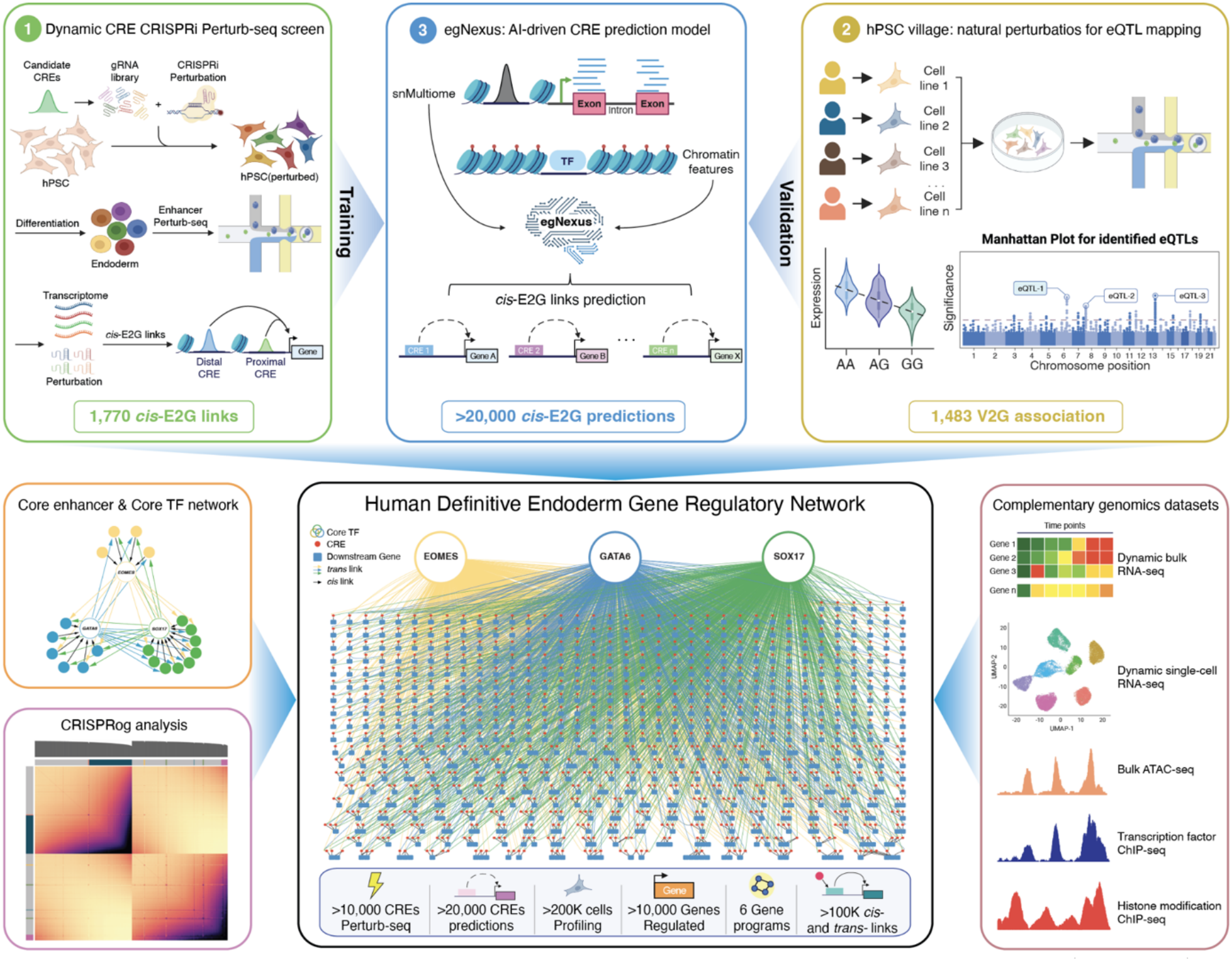
A genome-scale *cis*-regulatory atlas of human endoderm development. An integrated *cis*-regulatory atlas of human definitive endoderm by combining three complementary experimental and computational approaches: (1) a genome-scale CRE CRISPRi Perturb-seq screen, (2) an hPSC village eQTL mapping system, and (3) egNexus: A multiome-based AI-driven *cis*-E2G prediction model. The atlas contains more than 20K CREs regulating > 10K target genes through more than 110K experimentally validated or computationally predicted *cis*- and *trans*-regulatory interactions, supported by additional DE core regulatory circuit, CRISProg program analysis, and complementary genomics datasets.

## Results

### Genome-scale CRE CRISPRi Perturb-seq identified 1,770 *cis*-E2G links during human endoderm differentiation

To maximize the sensitivity of CRE discovery, we performed a genome-scale CRE CRISPRi Perturb-seq screen during the dynamic transition from human embryonic stem cells (hESCs) to DE, building on our previous finding that enhancer perturbation screens conducted during cell-state transitions are substantially more sensitive than those performed at steady state^1^. We designed a library targeting 10,569 ATAC-seq peaks located within 500 Kb of 827 genes upregulated during DE differentiation, as identified by bulk RNA-seq and scRNA-seq. Each candidate CRE was targeted by 3 to 4 guide RNAs (gRNAs), yielding a total library of 37,929 gRNAs, including negative controls (**Fig. 2a**). gRNAs were cloned into a lentiviral vector containing Capture Sequence 1^54^ for direct gRNA detection using the 10x Genomics Feature Barcode platform. To enable a genome-scale screen in a cost- and labor-efficient manner, we adopted a high-multiplicity-of-infection (MOI) strategy^26^, delivering an average of 15 gRNAs per cell into our previously established doxycycline-inducible dCas9–KRAB hESC line^1^ (**Fig. 2a and Extended Data Fig. 1a,b**). Cells were harvested 48h after DE induction (DE-48h) and subjected to single-cell transcriptome and gRNA profiling (**Fig. 2a**).

**Figure 2.**
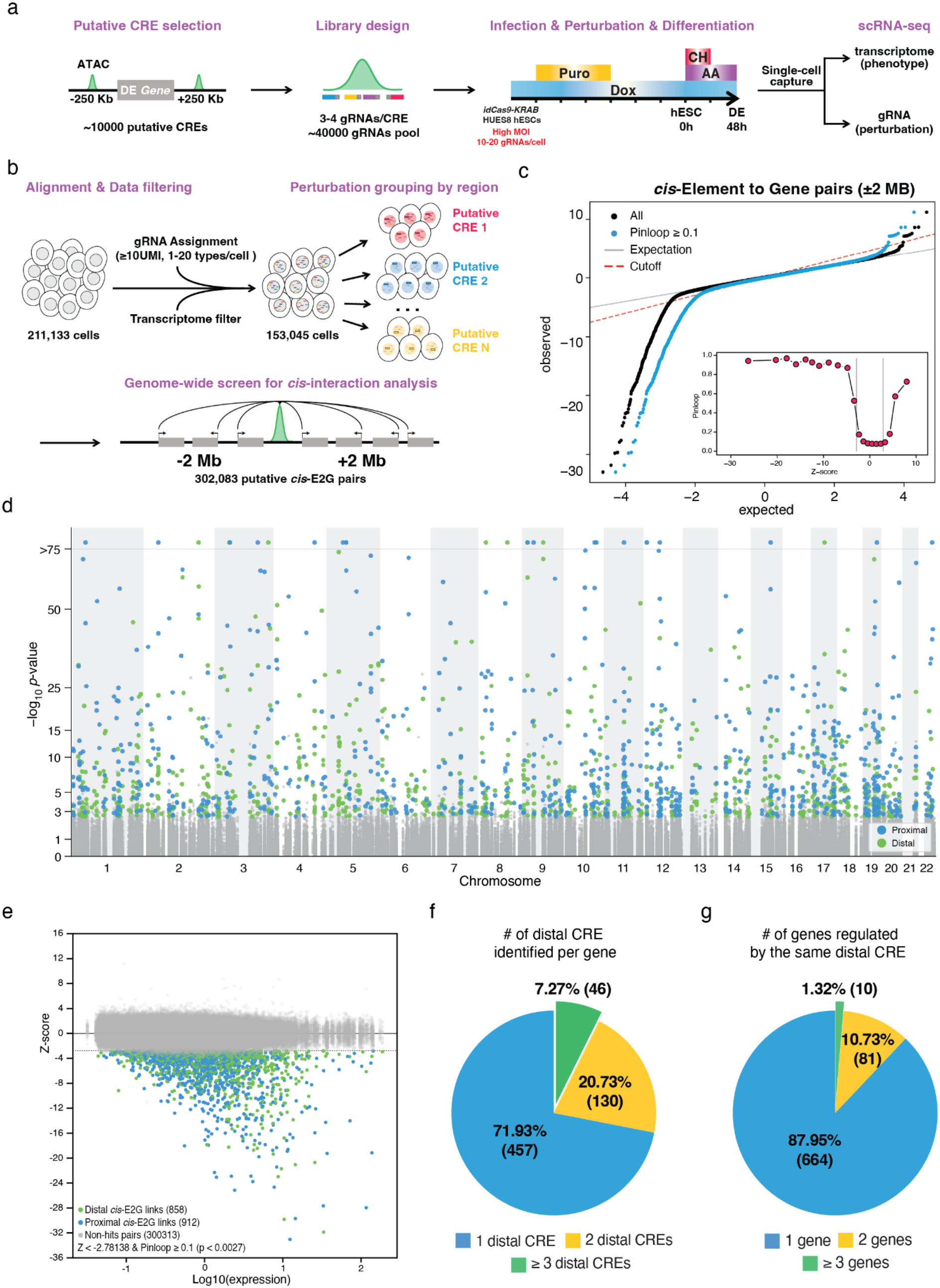
A genome-scale DE CRE CRISPRi Perturb-seq screen identified 1,770 *cis*-E2G links during hESC-DE cell state transition. a, The design of the DE CRE CRISPRi Perturb-seq screen. **b,** The analysis workflow for *cis*-interaction evaluation of the screen. **c,** The Q-Q plot to determine the significance threshold for hit calling. Each dot represents an individual *cis*-E2G pair. Black dots represent all evaluated pairs. Blue dots represent pairs with Pinloop ≥ 0.1. The Z-score threshold (-2.78138) is determined based on 50% enrichment over expected on the Q-Q plot (red dashed line). Inset, average Pinloop for *cis*-E2G pairs binned by Z-score. **d,** The Manhattan plot of the screen. The p-value cutoff is 2.7E-03, corresponding to a Z-score of -2.78138. **e,** The scatter plot of *cis*-E2G pairs Z-score distribution from the screen. Each dot represents an individual *cis*-E2G pair. The dashed line indicates the threshold of Z-score ≤ -2.78138. Gray dots represent non-hit pairs of Z-score > -2.78138. Blue dots represent proximal *cis*-E2G hits with |distance to TSS| ≤ 2 Kb. Green dots represent distal *cis*-E2G hits with |distance to TSS| > 2 Kb. **f,** The pie chart of the number of distal CREs identified per gene. **g,** The pie chart of the number of genes regulated by the same distal CRE.

Across 211,133 captured cells, we observed a median of 1,425 total gRNA UMIs and 10 distinct gRNAs per cell (≥10 UMIs per gRNA; **Extended Data Fig. 1c**). Cells with 1–20 detected gRNAs were retained for downstream analysis after transcriptomic quality filtering. To systematically map *cis*-interactions, each putative CRE was tested against all expressed genes within a 4 Mb genomic window, a wider span than used for library design so that long-range interactions were also evaluated, yielding 302,083 candidate *cis*-E2G pairs (**Fig. 2b**). For each pair, we compared cells carrying gRNAs targeting that CRE with all other cells. Building on our previous findings^1^, we next examined chromatin loop information at the pairs called significant by a 50% enrichment over expected on the Q-Q plot (**Fig. 2c**, **Methods**). Of these, 98.6% had Pinloop ≥ 0.1. Pinloop is the probability that a CRE and the gene’s promoter reside within the same CTCF-mediated chromatin loop, as estimated from CTCF ChIA-PET data^1^, and we previously showed that Pinloop ≥ 0.1 is an effective predictor of functional *cis*-regulatory interactions. Average Pinloop increases progressively with increasingly negative Z-scores (**Fig. 2c**, inset), indicating that *cis*-E2G pairs with stronger repression upon CRE perturbation are more likely to reside within the same CTCF loop, providing strong evidence that CTCF loops constrain enhancer–gene regulatory interactions^1^. Restricting the analysis to pairs with Pinloop ≥ 0.1 reduced the number of tests ∼5.4-fold, thereby increasing statistical power. This chromatin-loop-informed hit calling, at the same 50% enrichment-over-expected threshold (**Fig. 2c**, blue), identified a total of 1,770 significant *cis*-E2G links, comprising 912 proximal interactions (≤2 Kb from the transcription start site (TSS)) and 858 distal interactions (>2 Kb from the TSS) (**Fig. 2c,d,e and Extended Data Fig. 1d**). The 858 distal *cis*-E2G links involved 633 genes, of which 130 genes were associated with two distal CREs and 46 genes with three or more, indicating extensive combinatorial regulation (**Fig. 2f**). Conversely, 81 distal CREs regulated two genes and 10 regulated three or more genes, forming putative enhancer hubs^41,55–57^ (**Fig. 2g**).

### Validation of screen hits and distinct chromatin features at distal CREs

Having identified 1,770 *cis*-E2G links genome-wide, we next inspected individual loci. As exemplified at the *NODAL*, *MAML3* and *ERVH48-1* loci, elements with higher Pinloop showed stronger repression of the target gene upon CRISPRi, including both promoters and distal enhancers, whereas elements with low Pinloop showed little or no effect (**Fig. 3a and Extended Data Fig. 2a,b,c**). We next sought to validate 45 *cis*-E2G links individually, including 14 proximal and 31 distal interactions involving 14 target genes. The idCas9–KRAB hESC line was transduced separately with gRNAs targeting each candidate CRE or a non-targeting gRNA as a control. RT-qPCR analysis confirmed significant repression of the target gene expression in 42 of 45 links, including 28 of 31 distal links (90%), demonstrating the high confidence of screen-identified *cis*-regulatory interactions (**Fig. 3b,c,d**).

**Figure 3.**
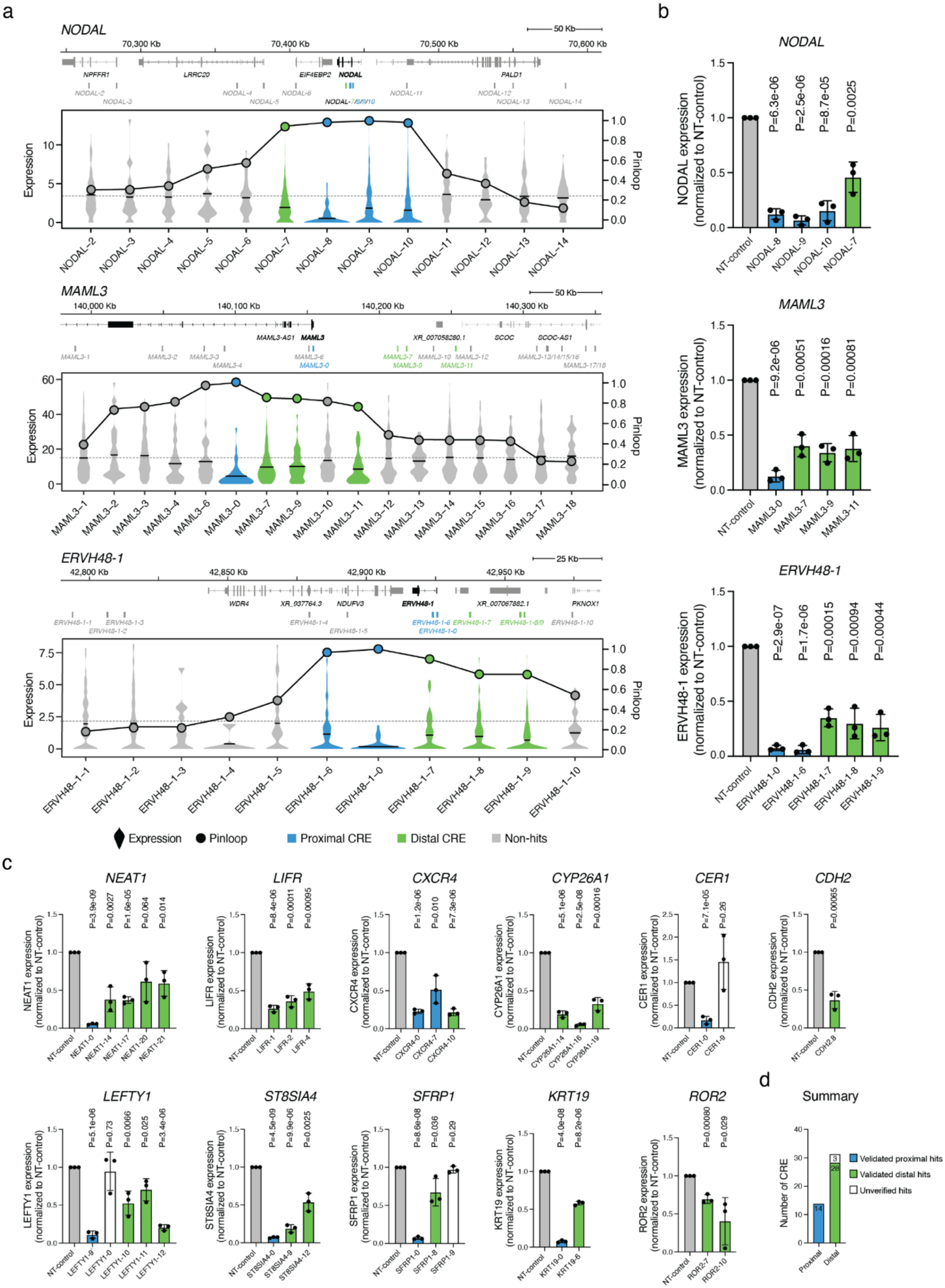
Validation of identified *cis*-E2G links with CRISPRi perturbation. a, Representative violin plots of each element perturbation effect on the target genes from the screen and the Pinloop of each element (dots) within the locus. Dashed lines indicate the average expression of all cells **b, c,** RT-qPCR shows that the expression of the cognate genes decreases with CRISPRi perturbation of the identified CREs on the left **(b)** and additional RT-qPCR validation of 32 CREs in 11 loci (**c**). n = 3 biologically independent experiments. Error bars indicate mean ± SD. Statistical analysis was performed by a two-tailed unpaired Student t-test. **d,** The summary of the RT-qPCR validation results.

This high-quality dataset allowed us to explore genomic features that can distinguish hit from non-hit elements, and proximal from distal hit elements. Motif enrichment analysis revealed promoter-associated motifs in proximal hit elements, whereas distal hit elements were enriched for motifs recognized by core DE transcription factors (TFs)^1^ (e.g., EOMES, GATA6, SOX17; **Fig. 4a**). Chromatin accessibility was comparable at hit and non-hit elements, with only a modest increase at distal hits (**Fig. 4b**). By contrast, H3K27ac signal and occupancy of EOMES, GATA6 and SOX17 were markedly higher at distal hit elements than at distal non-hit elements, whereas proximal hit and non-hit elements were indistinguishable by all of these features (**Fig. 4b**). Notably, GATA6 occupancy was near background at proximal elements and highest at distal hit elements, highlighting a central role for GATA6 in enhancer-driven gene regulation during DE differentiation^58,59^.

**Figure 4.**
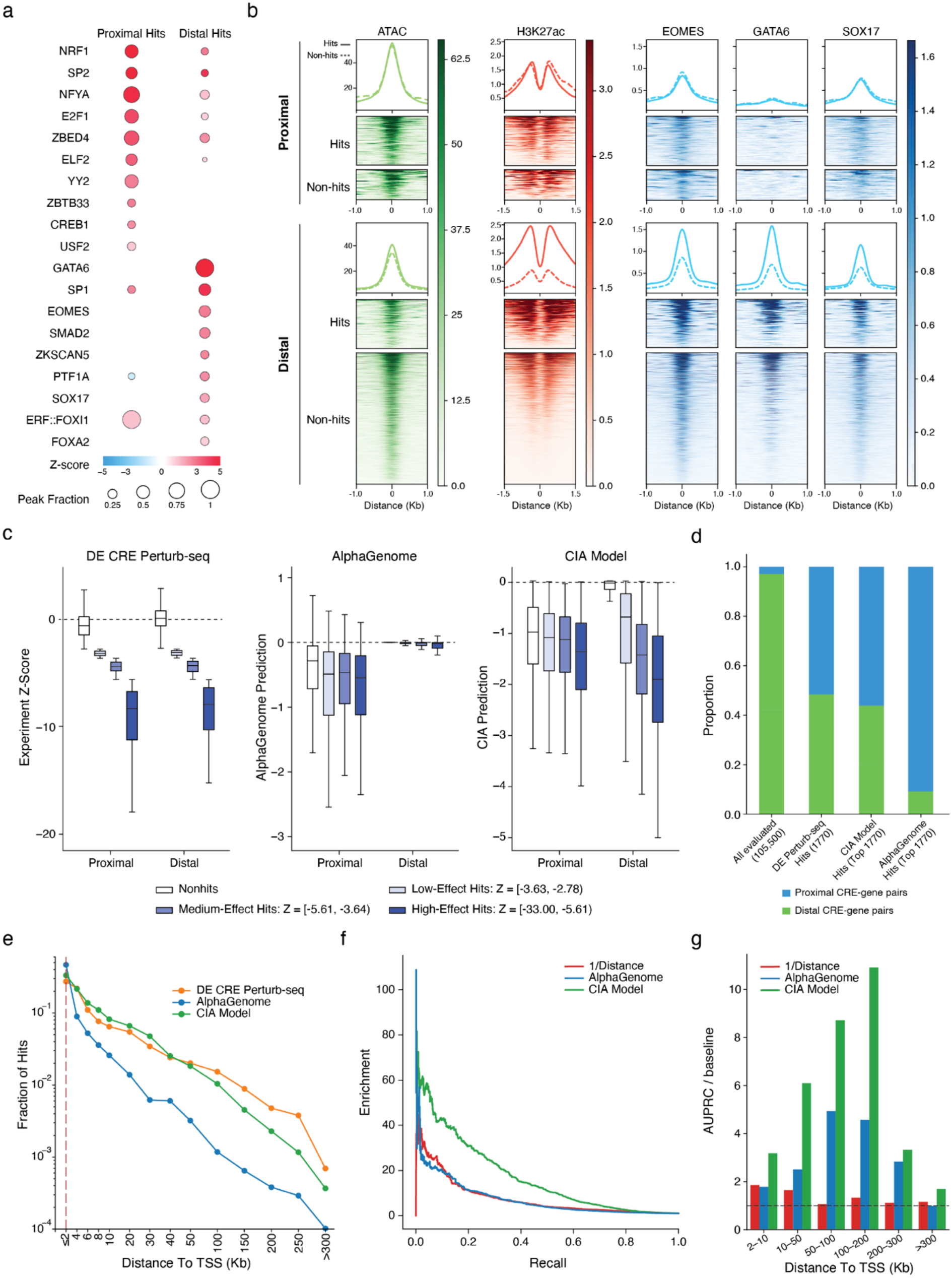
Characterization of CRE epigenomic profile and benchmarking distal *cis*-E2G linking. a, The suite of gkm-SVM and gkmPWM identifies motifs enriched in hit elements of the screen. Motifs found in distal hit elements are consistent with previously confirmed DE lineage-specific TF. Colors indicate enrichment strength, and dot sizes represent the fraction of elements containing the motifs. **b,** Tornado plot showing the strength of chromatin accessibility, H3K27ac marks, and TF occupancy at the perturbed elements. Elements are stratified by proximity to their nearest TSSs and whether they are ever called hit elements in this screen. The metaplot shows that, on average, distal hit elements have stronger H3K27ac and DE-specific TF binding than non-hit elements. **c,** Distribution of the AlphaGenome and CIA predicted score for *cis*-E2G pairs, where pairs were binned by experiment-derived Z-score. Significant links were evenly distributed into three bins. **d,** The fraction of *cis*-E2G pairs that are distal (>2 Kb) among all pairs and among pairs with the highest effect size or predicted scores. All evaluated pairs are those with AlphaGenome-predicted effect sizes. For each predictor, we considered the top 1,770 pairs by prediction as hit links, consistent with the number of significant links identified in this study. **e,** The fraction of hit links among all evaluated pairs, binned by distances between pairs. Similar to **(d)**, all evaluated pairs are defined as all pairs with AlphaGenome predictions, and hit links are defined as the 1,770 pairs with the highest predicted scores. For each bin, the fraction of hit links is computed as the ratio of hit links to all pairs in that bin. *cis*-E2G pairs in the leftmost bin (<2 Kb) are called proximal in **(a-d)**. **f,** Enrichment-recall plot for methods predicting distal *cis*-E2G links. **g,** Area under the enrichment-recall curve (AUERC) for the three methods predicting distal regulating links, where pairs evaluated are stratified by the distance separating them. AUERC of 1, shown with the black dashed line, indicates random guessing. Across all stratified distance bins, the CIA model consistently outperforms the two other methods.

### Assessment of AlphaGenome and the CIA model for predicting *cis*-E2G links

We next assessed whether existing computational methods can distinguish experimentally identified *cis*-E2G links, especially the distal ones, from non-regulating pairs. To answer this question, we compared the predictions from the CIA model^1^ with those from AlphaGenome^48^, a state-of-the-art sequence-based model for predicting regulatory variant effects, which has been applied to enhancer–gene predictions. We queried AlphaGenome’s RNA-seq variant-effect scorer with reference DNA sequences of the accessible elements and simulated element disruption by shuffling the same sequences (**Extended Data Fig. 3a**).

Among the significant links, experimentally measured effect sizes showed little association with genomic distance, whereas both models’ predicted effects were distance-dependent, with AlphaGenome showing the stronger dependence (**Extended Data Fig. 3b**). We then binned all evaluated *cis*-E2G pairs by measured effect size. CIA predicted progressively stronger effects across these bins, most clearly among distal pairs, whereas AlphaGenome assigned near-zero effects to distal pairs irrespective of their measured strength (**Fig. 4c**).

We then compared the 1,770 top-ranked pairs predicted by each method. Consistent with the experimental measurements, close to 50% of the top-ranked CIA pairs were distal pairs, whereas fewer than 10% of the top-ranked AlphaGenome pairs were distal (**Fig. 4d**). The difference became more apparent at finer distance resolutions. For distal pairs, AlphaGenome consistently underestimated the fraction of regulating pairs: both the experiment and the CIA model identified 22% of pairs 2-4 Kb apart as regulating, whereas AlphaGenome identified only 9% (**Fig. 4e**). The CIA model maintained an accurate estimate of the fraction of regulating pairs, relative to our experimental measurement, up to 50 Kb.

Finally, we assessed the two methods’ predictive power on distal *cis*-E2G links. For this comparison we defined significant pairs by Z-score alone, without the Pinloop filter, because the CIA score itself incorporates Pinloop. Pairs that did not reach significance cannot be assumed to be non-regulating, so precision is not directly interpretable; we therefore computed enrichment (precision divided by the baseline fraction of regulating pairs) and summarized it as the area under the enrichment–recall curve (AUERC). AlphaGenome performed slightly better than a distance-only baseline at identifying regulating pairs, whereas the CIA model achieved roughly twice the enrichment (**Fig. 4f**). Across distance bins, the CIA model consistently outperformed both AlphaGenome and the distance baseline (**Fig. 4g**).

### egNexus integrates CRISPRi Perturb-seq and single-nucleus multiome data to predict *cis-*E2G links

Although chromatin-based approaches provide valuable information for nominating *cis*-E2G interactions, chromatin activity and physical proximity alone do not fully resolve which distal regulatory elements functionally control their predicted target genes. We reasoned that jointly measured chromatin accessibility and transcription could provide complementary information by capturing regulatory relationships across cellular states during differentiation. To this end, we generated single-nucleus RNA+ATAC multiome (snMultiome) profiles from hESC-derived definitive endoderm (DE) cells (n = 7,306 nuclei), enabling paired measurements of chromatin accessibility and gene expression within individual nuclei. We then developed egNexus, a gradient boosting model trained on our DE genome-scale CRE CRISPRi Perturb-seq screen to predict *cis*-E2G links using snMultiome-derived features together with cell stage-matched bulk ATAC-seq, H3K27ac ChIP-seq, TF ChIP-seq (EOMES, GATA6, SOX17), and complementary genomic features (**Fig. 5a**, **Table 2, Methods**). To obtain chromosome-held-out predictions and minimize information leakage between model training and evaluation, we employed a leave-one-chromosome-out (LOCO) strategy similar to previous studies^43,47^, training on 21 chromosomes and predicting *cis*-E2G links on the held-out chromosome. Genomic distance to the TSS was the most informative feature, followed by multiome-derived ARC-E2G^47^, ABC^25^ and Signac^44^ scores and bulk H3K27ac ChIP-seq and ATAC-seq features (**Extended Data Fig. 4a**).

**Figure 5.**
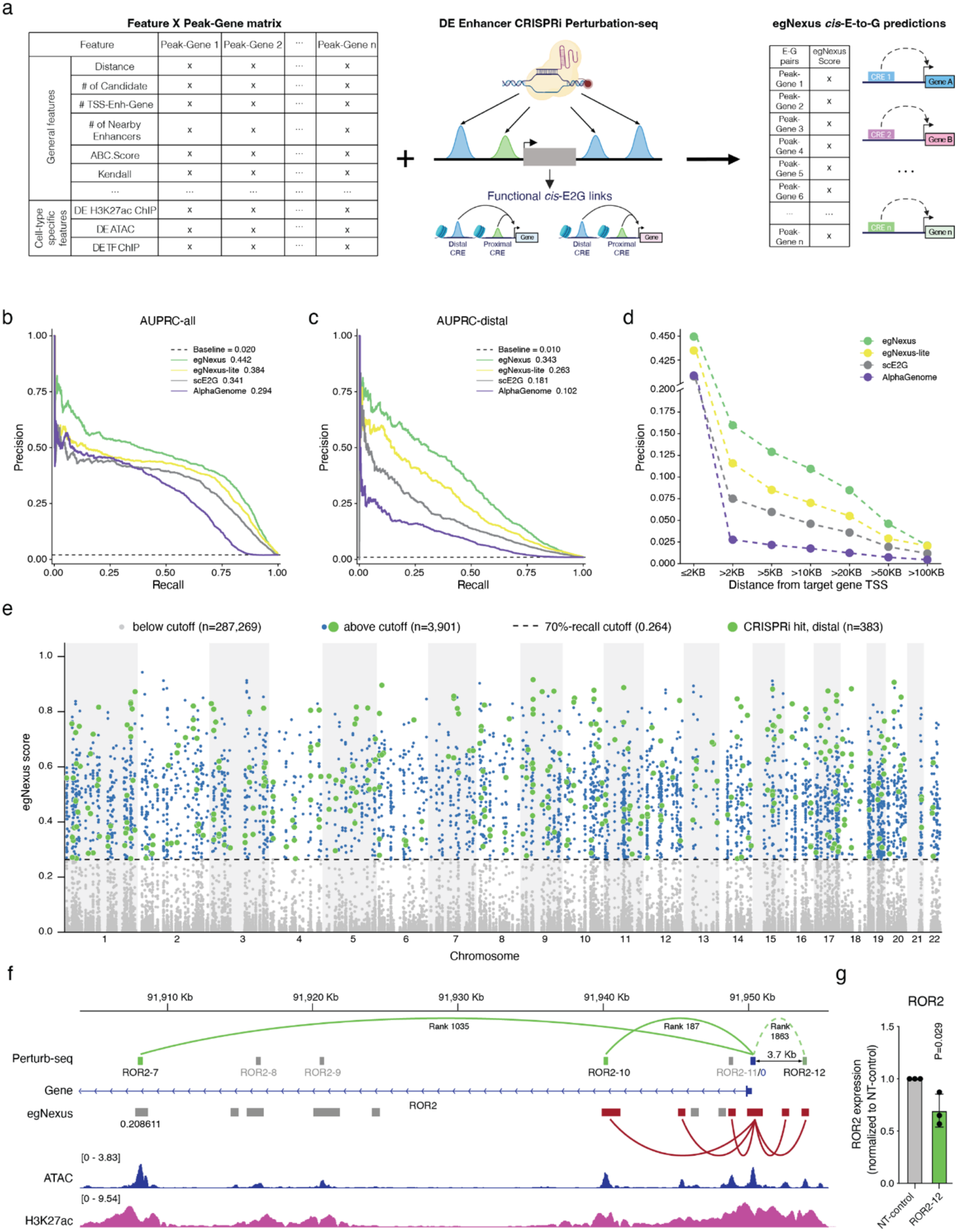
egNexus predicts *cis*-E2G links in definitive endoderm. **a**, Overview of egNexus. Candidate *cis*-E2G pairs are described by general snMultiome features and cell-type-specific bulk ATAC-seq, H3K27ac and transcription factor ChIP-seq features (left) and labeled with *cis*-E2G links from the DE CRE CRISPRi Perturb-seq screen (middle); the trained model scores every candidate pair (right). **b**, Precision–recall (PR) curves on held-out chromosomes for the 86,726 *cis*-E2G pairs scored by all four models. **c**, PR curves for the distal pairs (> 2 Kb from the TSS) among these pairs. **d**, Precision at 70% recall in each distance bin, with the threshold set within each bin. **e**, egNexus scores of all CRISPRi-tested *cis*-E2G pairs (n = 291,170) by genomic position. Pairs above the 70%-recall cutoff are colored, with distal CRISPRi hit elements highlighted. **f**, The *ROR2* locus. Top, CRISPRi identified hit elements (green, hits; gray, not significant; blue, *ROR2-0* at the TSS), with arcs from hit elements to the TSS labeled by screen rank and the suggestive *ROR2-12* link dashed. Middle, egNexus elements above (red, with arcs to the TSS) and below (gray) the 70%-recall cutoff, with the score of the *ROR2-7* element; 6 of the 8 *ROR2* elements above the cutoff lie in this region. Bottom, DE ATAC-seq and H3K27ac signal. **g**, *ROR2* expression by RT–qPCR after CRISPRi perturbation of *ROR2-12*, relative to the non-targeting (NT) control. n = 3 biologically independent experiments. Error bars indicate mean ± SD. Statistical analysis was performed by a two-tailed unpaired Student t-test.

We benchmarked egNexus against scE2G^47^ and AlphaGenome^48^ using experimentally identified *cis*-E2G links from the DE CRE CRISPRi Perturb-seq screen (**Methods**). egNexus achieved an area under the precision–recall curve (AUPRC) of 0.442 on the 86,726 candidate *cis*-E2G pairs scored by all three methods, compared with 0.341 for scE2G and 0.294 for AlphaGenome (**Fig. 5b**). Across all 249,517 candidate *cis*-E2G pairs, egNexus achieved an AUPRC of 0.440 compared with 0.338 for scE2G (**Extended Data Fig. 4b**). Notably, egNexus-lite, a reduced version of egNexus restricting to snMultiome features only, also outperformed scE2G. The improvement of egNexus and egNexus-lite over scE2G and AlphaGenome was particularly pronounced for distal *cis*-E2G pairs (>2 Kb from the gene TSS) (**Fig. 5c, Extended Data Fig. 4b**). These relative performance gains were also observed using the area under the receiver operating characteristic curve (**AUROC; Extended Data Fig. 4c**). Similar to ENCODE-rE2G^21^ and scE2G, we defined binarized egNexus and egNexus-lite *cis*-E2G links using prediction score thresholds corresponding to 70% recall of experimentally identified DE CRISPRi *cis*-E2G links on held-out chromosomes. At 70% recall within each distance bin, egNexus achieved the highest precision in every bin (**Fig. 5d**). To control for differences in the total number of predicted links, we thresholded egNexus at 70% recall of distal *cis*-E2G links from the CRISPRi screen and selected the top-ranked AlphaGenome and CIA predictions to match the number of links nominated by egNexus. We then compared their overlap with (i) experimentally identified distal *cis*-E2G links and (ii) near-missed *cis*-E2G pairs from the screen (-2.78138 < Z-score < -2, Pinloop ≥ 0.1). At matched prediction-set sizes, egNexus recovered 54% and 17% more experimentally identified distal *cis*-E2G links than AlphaGenome and CIA, respectively (**Extended Data Fig. 4d**). Similar improvements were observed for distal near-missed CRISPRi *cis*-E2G pairs (36% and 28%, respectively; **Extended Data Fig. 4e**). These findings suggest that egNexus not only improves recovery of validated distal regulatory interactions but also prioritizes additional candidate *cis*-E2G links with suggestive perturbational evidence for targeted experimental validation.

To visualize egNexus predictions across CRISPRi-identified regions, we plotted egNexus scores for all 291,170 tested *cis*-E2G pairs, of which 3,901 exceeded the 70%-recall cutoff, including 383 screen identified distal *cis*-E2G links (**Fig. 5e**). To examine these predictions at higher resolution, we next dissected the regulatory landscape of the *ROR2* locus, where egNexus nominated 8 candidate enhancers (**Fig. 5f**). Among these, *ROR2-10* enhancer-gene link was both nominated by egNexus and validated in the CRISPRi screen. *ROR2-7*, a distal enhancer located 42.1 Kb from the *ROR2* TSS and validated in the CRISPRi screen, received a subthreshold egNexus score of 0.21 (70% recall threshold = 0.26) and fell further below the corresponding scE2G threshold (score = 0.35; 70% recall threshold = 0.51). Notably, *ROR2-12*, located approximately 3.7 Kb from the TSS, exhibited a suggestive association in the original Perturb-seq screen (Z-score = -2.70559) but was strongly nominated by egNexus (score = 0.855). Targeted CRISPRi perturbation followed by RT-qPCR confirmed that perturbation of *ROR2-12* significantly reduced *ROR2* expression (P = 0.029; **Fig. 5g**). Together, these results illustrate how egNexus can prioritize functional regulatory interactions at a locus that were not confidently resolved by the initial genome-scale CRE screen.

We next assessed the generalizability of egNexus-lite using an independent CRISPRi enhancer–gene benchmark and ISSAAC-seq scRNA+ATAC multiome data^60^ in K562 cells. Despite being trained on the DE perturbation dataset, egNexus-lite retained substantial predictive performance in this distinct cellular context, achieving an AUPRC of 0.608, compared with 0.681 for scE2G trained using the K562 CRISPRi and multiome datasets (**Extended Data Fig. 4f,g**). These results support the transferability of the snMultiome-based prediction framework across cellular contexts, even without perturbation-based retraining in the target cell type, while also highlighting the value of cell-type-matched perturbation data for further improving performance.

### Genetic variation in a controlled hPSC village provides orthogonal support for regulatory interactions

To complement experimental perturbation-based and multiome-based *cis*-E2G mapping with genetic evidence, we established a hPSC village comprising 44 genetically distinct hPSC lines pooled and differentiated together into DE; we generated single-cell transcriptomic profiles from 26,595 cells at the ES stage and 21,288 cells at the DE stage (**Fig. 6a**). We genetically demultiplexed the pooled single-cell profiles to assign cells to their respective donor lines based on the SNPs identified from the whole-genome sequencing (**Methods**), enabling donor-resolved analysis of gene expression. Although the modest number of donor lines limits power for genome-wide eQTL discovery, the pooled culture and differentiation environment may reduce non-genetic variation and increase the relative contribution of genetic effects to gene expression, providing a controlled setting for investigating suggestive regulatory associations. We confirmed that no individual donor line contributed more than 10.2% of cells (median 426 cells per line; **Extended Data Fig. 5a**). We then mapped genetic associations with gene expression in DE using a linear mixed model (LMM) implemented in limixQTL^33,61,62^ and leveraged these associations to seek independent genetic support for suggestive regulatory interactions identified through our enhancer–gene mapping framework.

**Figure 6.**
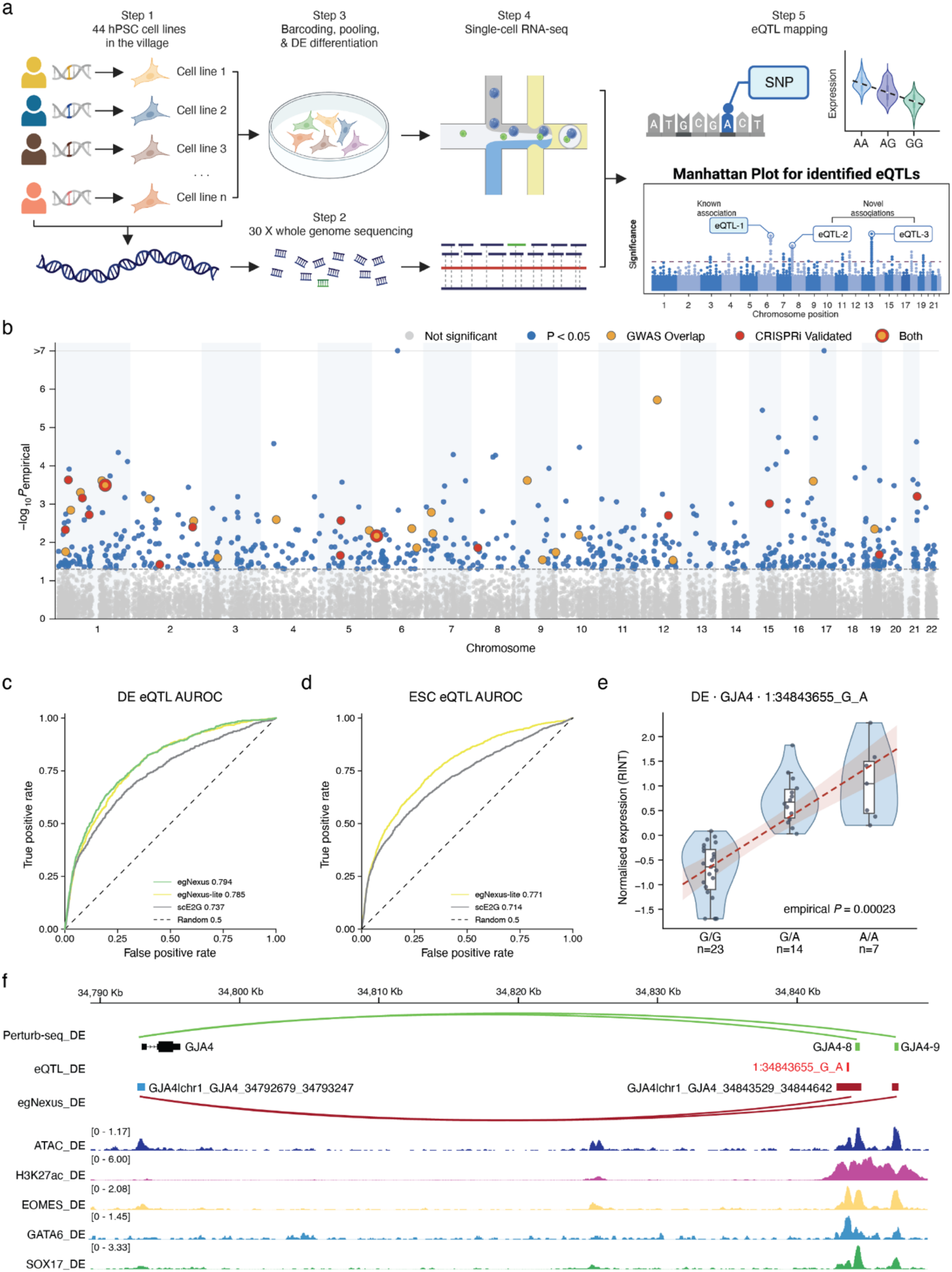
Genetic variation in a hPSC village supports perturbation-trained *cis*-E2G predictions. **a**, Village eQTL design. A village of 44 hPSC lines was whole-genome sequenced, pooled, differentiated together to DE, profiled by scRNA-seq and genetically demultiplexed; *cis*-eQTLs were mapped across the 44 lines detected. **b**, *cis*-eQTL results at the DE stage; each dot is the lead variant of one gene. Blue, lead variant with nominal and permutation P < 0.05 (665 genes); orange, a P < 0.05 variant in a fine-mapped GWAS credible set (PIP > 0.2; 23 genes); red, a P < 0.05 variant in a CRISPRi hit element for the same gene (15 genes); red with orange center, both. Dashed line, P = 0.05; values above 7 are capped. **c**, Receiver operating characteristic (ROC) curves for recovering eQTL-supported *cis*-E2G pairs at the DE stage. Positives, elements containing a variant with nominal and permutation P < 0.05 for the gene; negatives, elements whose tested variants did not reach P < 0.05. **d**, ROC curves for eQTL-supported pairs at the ES stage. **e**, *GJA4* expression by genotype at the lead variant rs11263840 (chr1:34843655 G>A) across 44 lines. Expression, rank-based inverse-normal transformed pseudobulk; boxes, median and interquartile range; dashed line and band, linear fit and 95% confidence interval; P, permutation P value. **f**, The *GJA4* locus: CRISPRi hit elements *GJA4-8* and *GJA4-9*, the eQTL variant, egNexus-predicted elements linked to *GJA4*, and DE ATAC-seq, H3K27ac and transcription factor ChIP-seq signal.

Overall, we identified 59 eGenes (genes whose expression is associated with at least one nearby genetic variant) at FDR < 10% (limixQTL permutation test). As a secondary analysis, we performed an analogous eQTL association analysis of cells at the ES stage, identifying 126 eGenes at FDR < 10%; the ESC and DE stages shared 22 eGenes. Among the 51 DE eGenes scored by egNexus, 24 of their 91 egNexus *cis*-E2G links (26%) contained an FDR-significant variant for the same gene. At the ES stage, 58 of the 168 egNexus-lite *cis*-E2G links for the 107 scored eGenes (35%) contained an FDR-significant variant for the same gene. Given the limited power for genome-wide eQTL discovery, all subsequent analyses used a relaxed threshold of both nominal and permutation P < 0.05 for visualization, benchmarking and integrative analyses with the perturbation- and multiome-derived associations. Of the 12,411 genes tested in DE, 665 had a lead variant at P < 0.05 (**Fig. 6b**). We highlight genes with a nominal P < 0.05 variant that overlaps fine-mapped GWAS variants (PIP > 0.2) across 94 UK Biobank traits^63,64^ (mean GWAS sample size = 332,700; 23 genes), or that falls within an enhancer functionally linked to the same gene by our CRISPRi Perturb-seq screen (15 genes) (**Fig. 6b**); the corresponding ESC analysis, highlighting GWAS overlaps, is shown in **Extended Data Fig. 5b.** Representative *cis*-eQTL associations in DE and ESC are shown in **Extended Data Fig. 5c** and **5d**, respectively.

We intersected *cis*-eQTL variants at P < 0.05 (nominal and permutation) with accessible chromatin regions from our snMultiome data and assigned these regions to the associated genes, yielding 702 variant-overlapping *cis*-E2G links. We then used these genetically supported *cis*-E2G links as an independent benchmark to compare egNexus, egNexus-lite and scE2G. Given the sparsity and incomplete ascertainment of genetically supported *cis*-E2G links in the hPSC village, we used AUROC as our primary evaluation metric, rather than AUPRC, to assess the recovery of genetically supported interactions. In the matched DE stage, egNexus and egNexus-lite achieved high AUROCs of 0.794 and 0.785, respectively, compared with 0.737 for scE2G (**Fig. 6c**). Notably, when transferred to the ESC stage, on which neither model was trained, egNexus-lite retained higher AUROC than scE2G (0.771 versus 0.714; **Fig. 6d**). This demonstrates that egNexus-lite can leverage cell-state-specific multiome features to prioritize genetically supported regulatory interactions in a distinct developmental state without requiring additional perturbation-based training. Similar comparative results were observed when using the AUERC metric following previous study^43^ (**Extended Data Fig. 5e,f**). Together, these results demonstrate that perturbation-trained enhancer–gene predictions capture regulatory interactions independently supported by natural genetic variation, with predictive performance extending across developmental stages.

Finally, we examined the *GJA4* locus to illustrate convergence between the three complementary regulatory maps. At this locus, the lead *cis*-eQTL variant rs11263840 (chr1:34843655_G_A) was associated with *GJA4* expression, with allele A showing a positive effect (β = 0.95, permutation P = 2.3 × 10^-4^) (**Fig. 6e**). This variant overlapped ATAC-seq and H3K27ac peaks in definitive endoderm, as well as ChIP-seq peaks for the key developmental transcription factors GATA6, SOX17, and EOMES (**Fig. 6f**). The variant also overlapped an enhancer predicted by egNexus to regulate *GJA4* (score = 0.61; 70% recall threshold = 0.26), located 51 Kb from the *GJA4* TSS. Although the variant itself was not within an element targeted by our CRISPRi screen, this egNexus-predicted enhancer also overlapped the CRISPRi-targeted element *GJA4-8*, located 536 bp from the variant, whose perturbation significantly reduced *GJA4* expression (fold change = 0.43, P = 4.4 × 10^-4^). A second targeted element ∼3 Kb further from the TSS, *GJA4-9*, also reduced *GJA4* expression (fold change = 0.08, P = 1.4 × 10^-4^). Thus, the village eQTL and egNexus jointly nominate a regulatory element whose function is independently supported by CRISPRi perturbation of an overlapping element. The convergence of genetic association, perturbational evidence, and egNexus prediction at this locus illustrates how complementary modalities can refine candidate regulatory interactions that remain incompletely resolved by any individual approach.

### CRE perturbations link *cis*-regulatory interactions to *trans*-acting developmental programs

Our analyses thus far defined *cis*-regulatory interactions linking CREs to their target genes through experimental perturbation, multiome-derived prediction, and natural genetic variation. However, perturbing a CRE may propagate beyond its direct *cis* target to alter downstream genes in *trans* through the *cis* target. Because individual *trans* effects are weak and testing every CRE perturbation against every gene imposes a severe multiple-testing burden, we built CRISProg, a pipeline that adapts gene-program-based approaches from *trans*-eQTL mapping^65^ to test whether CRE perturbations coordinately alter the activity of downstream gene programs (**Fig. 7a**).

**Figure 7.**
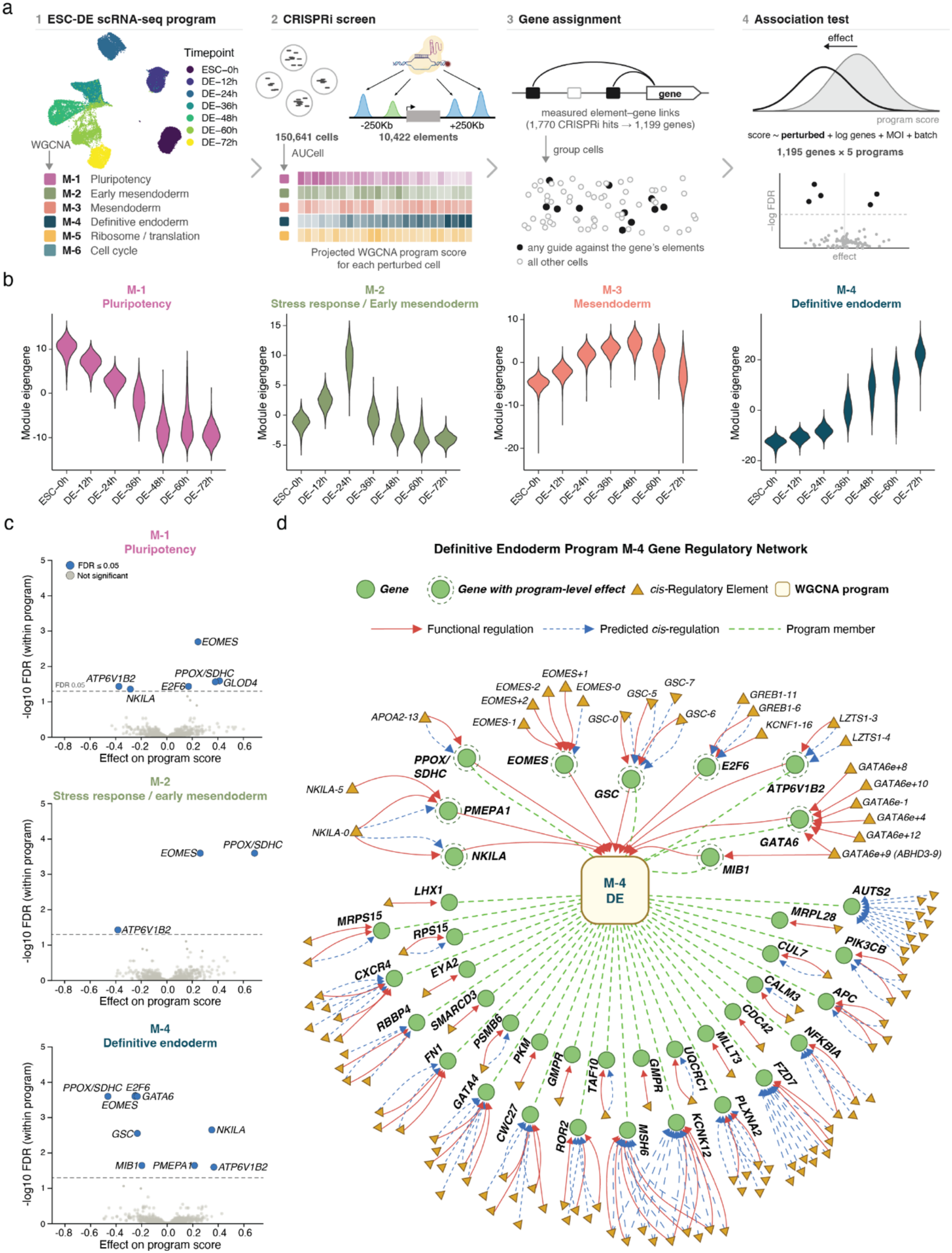
CRE perturbations act in *trans* on developmental gene programs. **a**, Overview of the analysis. (1) Gene programs (M-1 to M-6) were defined by hdWGCNA on an scRNA-seq time course of DE differentiation (ESC-0h to DE-72h). (2) Program activity was scored with AUCell in each cell of the DE CRE CRISPRi Perturb-seq screen (150,641 cells; 10,422 targeted elements after filtering). (3) Cells were assigned to the target genes of the 1,770 CRISPRi *cis*-E2G links (1,199 genes); cells with any gRNA against a gene’s CREs were compared with all other cells. (4) Associations between perturbation and program activity were tested for 1,195 genes and 5 programs, adjusting for detected genes, MOI and batch (Methods). **b**, Module eigengenes of M-1 (pluripotency), M-2 (early mesendoderm), M-3 (mesendoderm) and M-4 (definitive endoderm) across the time course. **c**, Gene–program associations for M-1, M-2 and M-4. Genes sharing CREs were tested together (*PPOX/SDHC*). **d**, Regulatory network of the definitive endoderm program M-4 and its nine regulators.

We defined programs using hdWGCNA^66^ applied to an independent scRNA-seq time course from hESCs (ESC-0h) to DE-72h^1^ and quantified cell-level program activity using the AUCell method^67^ (**Fig. 7a; Extended Data Fig. 6a; Methods**). We identified 5 programs that captured major transcriptional states along the developmental trajectory: pluripotency (M-1), stress response/early mesendoderm (M-2), mesendoderm (M-3), definitive endoderm (M-4), and ribosome/translation (M-5) (**Fig. 7b, Extended Data Fig. 6b**). A sixth program, representative of cell cycle, did not change between time points and was not analyzed (**Extended Data Fig. 6b**). To increase power to detect program-level *trans*-regulatory effects, we aggregated CRE perturbations at the level of their experimentally identified *cis* target genes (**Fig. 7a**). A cell was considered perturbed for a gene if it carried a gRNA targeting any CRE functionally linked to that gene by our CRISPRi screen, yielding 1,195 testable genes. For each gene and program, we compared program activity between perturbed and other cells, adjusting for the number of detected genes, the number of perturbed elements per cell and batch, and assessed significance by permutation with FDR control within each program (**Methods**).

Across the 5 development-related gene programs, we identified 18 significant gene–program associations involving 10 distinct regulator genes (FDR < 0.05; **Fig. 7c**). The DE program M-4 had the largest number of regulators (9), followed by the pluripotency program M-1 (6) and the early mesendoderm program M-2 (3); no significant regulators were identified for M-5 or M-3. These perturbations shifted cells consistently along the differentiation trajectory (**Fig. 7c**). Knockdown of seven regulators held cells in a less differentiated state, lowering the DE program M-4, raising the pluripotency program M-1, or both (*EOMES*, *GATA6*, *GSC*, *E2F6*, *PPOX/SDHC*, *MIB1* and *GLOD4*). Knockdown of the other three (*PMEPA1*, *NKILA* and *ATP6V1B2*) had the opposite effect, raising M-4 (**Fig. 7c**). Whenever a knockdown changed more than one program, the early and late programs moved in opposite directions. Notably, *EOMES* is a key effector of Nodal–SMAD2/3 signaling during endoderm specification^68,69^, and its opposing effects on early and late developmental programs are consistent with its established role in driving the transition from pluripotency toward DE^70^. For the late-stage DE M-4 program, we present a network visualization of its regulatory CREs and screen-identified and egNexus-predicted *cis* target genes (**Fig. 7d**). Because M-4 is a large program (2,318 genes) and 5 of its 9 regulators are themselves M-4 members, we tested whether the program-level associations were disproportionately driven by changes in the regulator genes themselves by assessing the effect of each regulator perturbation on the expression of individual genes. Each knockdown significantly changed 13–145 other M-4 genes (FDR < 0.05; 391 distinct genes in total), and for 8 of the 9 regulators (all except *PPOX/SDHC*, which lowered M-4 through small, widespread changes), the fraction of M-4 genes that changed was 1.7–3.2 times higher than the fraction of all genes that changed (**Extended Data Fig. 6c**). We therefore found no evidence for such a bias: the regulators act on the program as a whole, not only on their own expression. The affected genes differed largely between regulators, except for two pairs that share a CRE and therefore overlapping perturbed cells (*GATA6* and *MIB1*; *PMEPA1* and *NKILA*). These regulator-specific program subsets were enriched for distinct biological pathways relative to all M-4 genes, including response to BMP for *GSC* knockdown (*FST*, *LEFTY1*, *LEFTY2* and *SFRP1*), cholesterol metabolism for *ATP6V1B2* knockdown (*APOC1*, *APOE* and *NPC2*), and muscle contraction for *GATA6* knockdown (**Extended Data Fig. 6d**).

Knockdown of *PPOX/SDHC* strongly increased M-2 activity and was accompanied by coordinated activation of the HRI–ATF4 stress-response pathway, the top-enriched pathway in M-2 (**Extended Data Fig. 6e**): 12 of 14 pathway genes increased (gene-set rank test P = 7 × 10^−6^; **Extended Data Fig. 6f**), consistent with a response to impaired heme biosynthesis and mitochondrial function^71–73^. Four of the six HRI pathway genes within M-2 also showed nominally significant expression changes following *PPOX/SDHC* knockdown (*ATF4*, *CEBPB*, *TRIB3* and *CEBPG*, all increased). We also present a network visualization of regulatory CREs and screen-identified and egNexus-predicted *cis* target genes for early mesendoderm M-2 program (**Extended Data Fig. 6g**).

Together, these analyses extend our enhancer–gene atlas from *cis*-regulatory interactions to downstream transcriptional programs, linking CREs through their direct target genes to coordinated changes in developmental cell state and revealing distinct developmental and stress-response pathways through which *cis*-regulatory perturbations propagate in *trans*.

### Interactive web resources for exploring the human definitive endoderm regulatory landscape

To facilitate exploration of the comprehensive gene regulatory networks underlying individual gene programs, we established the ***[Definitive Endoderm Regulon Atlas](https://claude.ai/artifact/UcJXzdmDgTVb7zzy6KXg7D?sk=uFwtnLFNfcYwTMsZHqwQAw)***, a web resource encompassing 49,111 CREs regulating 15,975 target genes through more than 110,000 experimentally validated or computationally predicted *cis*- and *trans*-regulatory interactions from this study. In parallel, by integrating our DE TF Perturb-seq study (manuscript in preparation) and additional developmental datasets^1^, we created the ***[Endoderm Perturb-Seq Browser](https://huangfulab.com/endoderm-perturbseq)***, enabling the global research community to explore a comprehensive DE resource spanning transcriptomes, chromatin landscapes, functional genomics, and computational modeling across multiple time points during the hPSC-to-DE transition. Together, these resources provide an integrated platform for investigating developmental gene regulation, uncovering general principles of gene regulatory grammar, and advancing biological and disease discovery, while offering high-quality, experimentally grounded datasets for machine learning and AI model development.

## Discussion

In this study, we established a *cis*-regulatory atlas of human endoderm differentiation by integrating a genome-scale CRISPRi Perturb-seq screen, single-cell multiomics, and eQTL mapping in a genetically diverse hPSC village. Our screen identified 1,770 experimentally supported *cis*-E2G links, the largest perturbation-derived enhancer–gene map to date in a developmental system, providing the training data for egNexus. Village eQTLs offered independent genetic support for these links and predictions, and CRISProg extended the atlas from direct *cis*-regulatory interactions to downstream developmental programs. Together, this multimodal atlas and predictive framework provide a foundation for investigating *cis*-E2G interactions across additional cellular and developmental contexts, and could be combined with TF Perturb-seq to reconstruct multilayer regulatory networks linking TFs to their CREs, target genes, and downstream programs.

An important insight from our study is that accurate *cis*-E2G prediction hinges on context-matched perturbation data. Single-cell multiome is now broadly available across cell and tissue types, yet the functional perturbation data needed to train these models remain scarce and difficult to scale, especially in developmental and primary cell contexts. Both egNexus-lite and scE2G transferred across cell types, yet each performed best in the cell type from which its perturbation labels derived (egNexus-lite in DE, scE2G in K562). egNexus agreed with village eQTLs better than scE2G in DE, as did egNexus-lite in ESCs, a stage on which neither model was trained, providing independent genetic support for the predictions. In contrast to the numerous distal interactions recovered by our CRISPRi screen and egNexus, the sequence-based AI model, AlphaGenome, concentrated its predictions near target genes and recovered fewer distal interactions^48^. This may reflect (i) the underrepresentation of early developmental systems in its training data and (ii) the difficulty of learning context-specific distal *cis*-E2G interactions from heterogeneous genomic datasets. Whether scaling or fine-tuning can close this gap remains unclear; our benchmarking points to the source of training data as the key limitation, motivating the generation of context-matched perturbation data and highlighting the potential value of training models across diverse cellular contexts to improve transferability.

Several challenges remain. First, although our CRISPRi Perturb-seq screen targeted more than 10,000 candidate CREs, one of the largest such screens to date, it was not exhaustive, and comprehensive perturbation of the noncoding genome remains beyond current throughput. Second, like all CRISPRi screens used to train or benchmark enhancer–gene models, our screen’s sensitivity depends on guide RNA efficiency, perturbation strength, and the number of cells profiled, so the resulting labels may be biased toward stronger, more readily detected effects, with weaker interactions classified as negatives. Two complementary improvements could recover these weaker links: stronger effectors (for example, ZIM3-MeCP2^74^) and complete CRE deletion would strengthen the perturbation, while deeper sampling, aided by our high-MOI design and the falling cost of single-cell sequencing, would improve detection. Because CRISPRi silences a local chromatin region rather than individual bases, base or prime editing would help resolve closely spaced elements and directly test the function of individual sequence variants. Third, although village eQTL mapping has limited power and linkage disequilibrium obscures causal variants, CRISPRi perturbation and egNexus predictions can resolve the specific CREs and candidate variants underlying these signals; as villages grow and the three modalities are combined, this integrated approach could improve systematic mapping of noncoding variants to their target genes. Fourth, egNexus was trained primarily on single-cell multiome features without measured 3D contact information. Emerging single-cell methods that jointly profile chromosome conformation with the transcriptome or methylome now resolve 3D genome organization at cell-type resolution^75,76^, including across human developmental trajectories^75^, and would supply cell-state-matched contact features to improve prediction of distal interactions.

These data also open several future directions with disease implications. First, our Perturb-seq screen resolved the effect of each element individually rather than in combination, leaving two gaps: weak or shadow enhancers whose function emerges only when another element is also perturbed, and the combinatorial logic by which enhancers at a locus jointly set gene dosage. Lineage specification is highly sensitive to gene dosage, and different expression levels can yield distinct phenotypes^77^; because enhancers jointly set this dosage, individually tolerated variants may combine to shift a gene beyond its tolerated range, while in complex, polygenic traits many small-effect variants converge on shared genes and pathways. Multiplexed, within-locus perturbation could address both gaps, recovering these hidden elements and distinguishing additive, buffering, and synergistic interactions among enhancers. Second, hPSC differentiation provides access to successive developmental stages and to endoderm-derived organs, including the pancreas, liver, lung, and gut. These organs are affected by both common and rare disease, so extending this framework across these fates, together with the links and predictions reported here, would provide a resource for assigning noncoding risk variants to their target genes, as illustrated by the long-range *ONECUT1* enhancer harboring a T2D diabetes risk variant^7^, and experimentally grounded data for training and benchmarking models of the regulatory genome.

## Acknowledgement

We acknowledge the assistance from the following Memorial Sloan Kettering Cancer Center (MSKCC) Cores: Molecular Cytogenetics, Flow Cytometry, Gene Editing & Screening, Integrated Genomics Operation, Molecular Cytogenetics, and Stem Cell Research. We thank R. Garippa and S. Mehta for assistance with CRISPR library generation; members of D.H. ’s, M.B. ’s and K.D. ’s laboratories for insightful advice. This work was supported by National Institutes of Health grants U01HG012051 (D.H., M.B. and T.V.), U01DK128852 (D.H.), UM1HG012654 (D.H., L.S. and T.V.), R01HG012367, U01HG009380 and R56HG012110 (M.B.), and R00HG012203 and R01HG014008 (K.K.D.). Additional support was provided by the Josie Robertson Investigator Program (K.K.D.) and the NIH/NCI MSKCC Cancer Center Support Grant P30CA008748.

## Author contributions

R.L., K.K.D., M.A.B., and D.H. devised experiments and interpreted results. R.L. performed most experiments and analyzed the results. D.H., L.S., T.V., and T.Z. jointly acquired the hPSC lines and co-funded whole-genome sequencing for the village experiment. T.Z. supervised and A.Z. performed pooling of the hPSC lines into a village; X.W. and R.L. performed the village differentiation and scRNA-seq. M.A.B. performed CRISPRi Perturb-seq screen data analysis, with contributions from R.L.. K.K.D. supervised and B.T. developed the egNexus model, with contributions from T.F., and K.G.. B.T. performed hPSC village eQTL analysis, with contributions from N.H., and H.C.. B.T., D.T. and D.H. performed gene program analysis and built the DE Perturb-seq resource websites. Y.Y. performed motif enrichment analysis and prediction evaluation of AlphaGenome and CIA models. J.Y. assisted with RT-qPCR validation. R.L., B.T., Y.Y., M.A.B., K.K.D. and D.H. wrote the manuscript; all other authors provided editorial advice.

## Competing interests

Authors declare that they have no competing interests.

---

**Extended Data Fig. 1:**
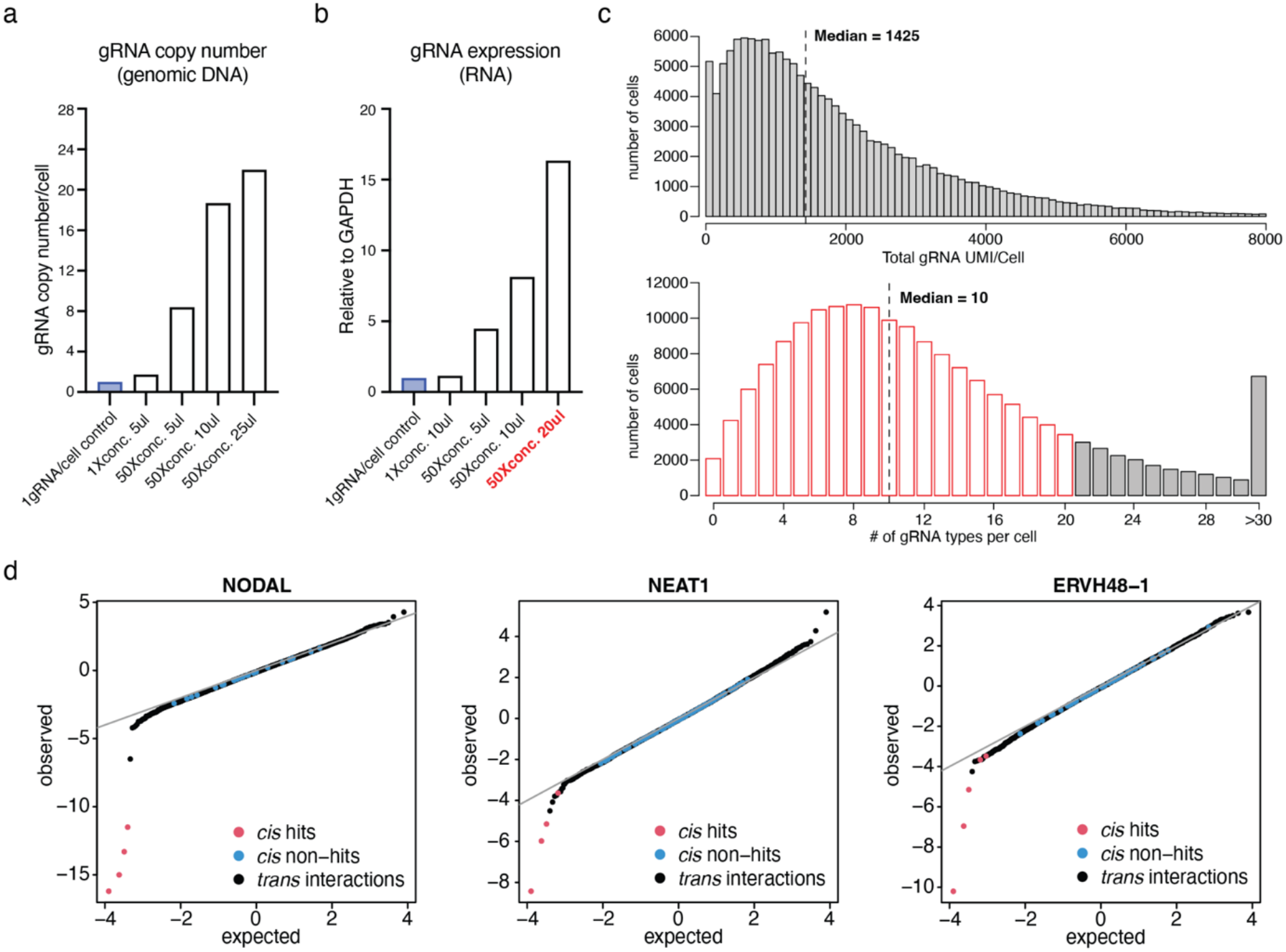
Supporting data for genome-scale DE CRE CRISPRi perturb-seq screen. a,b, Lentiviral titres were quantified by qPCR at both genomic DNA (**a**) and RNA (**b**) levels. n = 1 biologically independent experiment. **c,** Histogram of total gRNA UMIs per cell (top) and number of gRNA types per cell (bottom) from the DE CRE CRISPRi perturb-seq screen. **d,** Q-Q plots of representative loci. Blue dots represent non-hit elements. Red dots represent hit elements. Black dots represent *trans* interactions.

**Extended Data Fig. 2:**
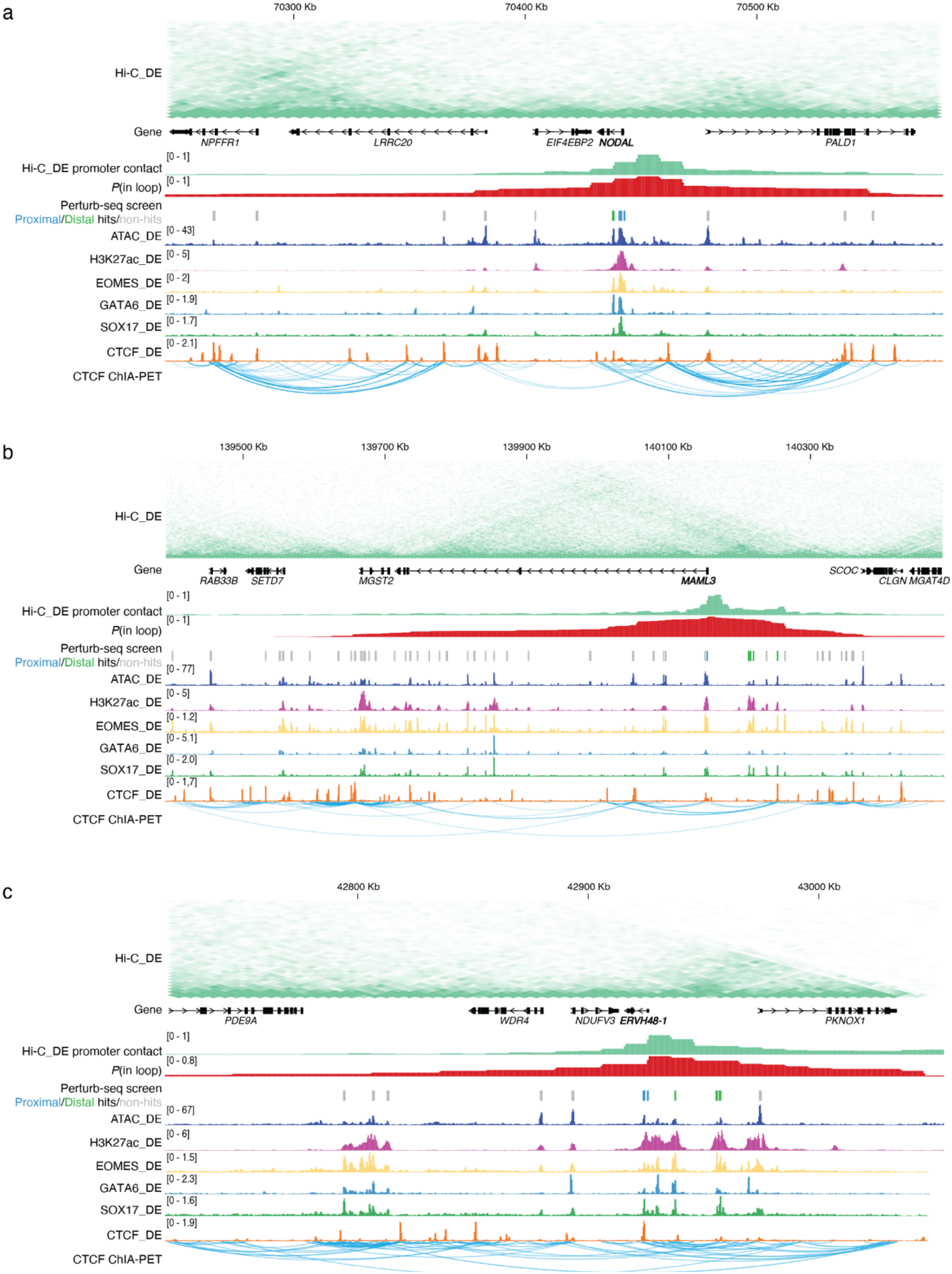
Supporting data for screen hit element validation and chromatin feature analysis. a,b,c, Chromatin conformation and features at the *Nodal* locus (**a**), *MAML3* locus (**b**), and *ERVH48-1* locus (**c**).

**Extended Data Fig. 3.**
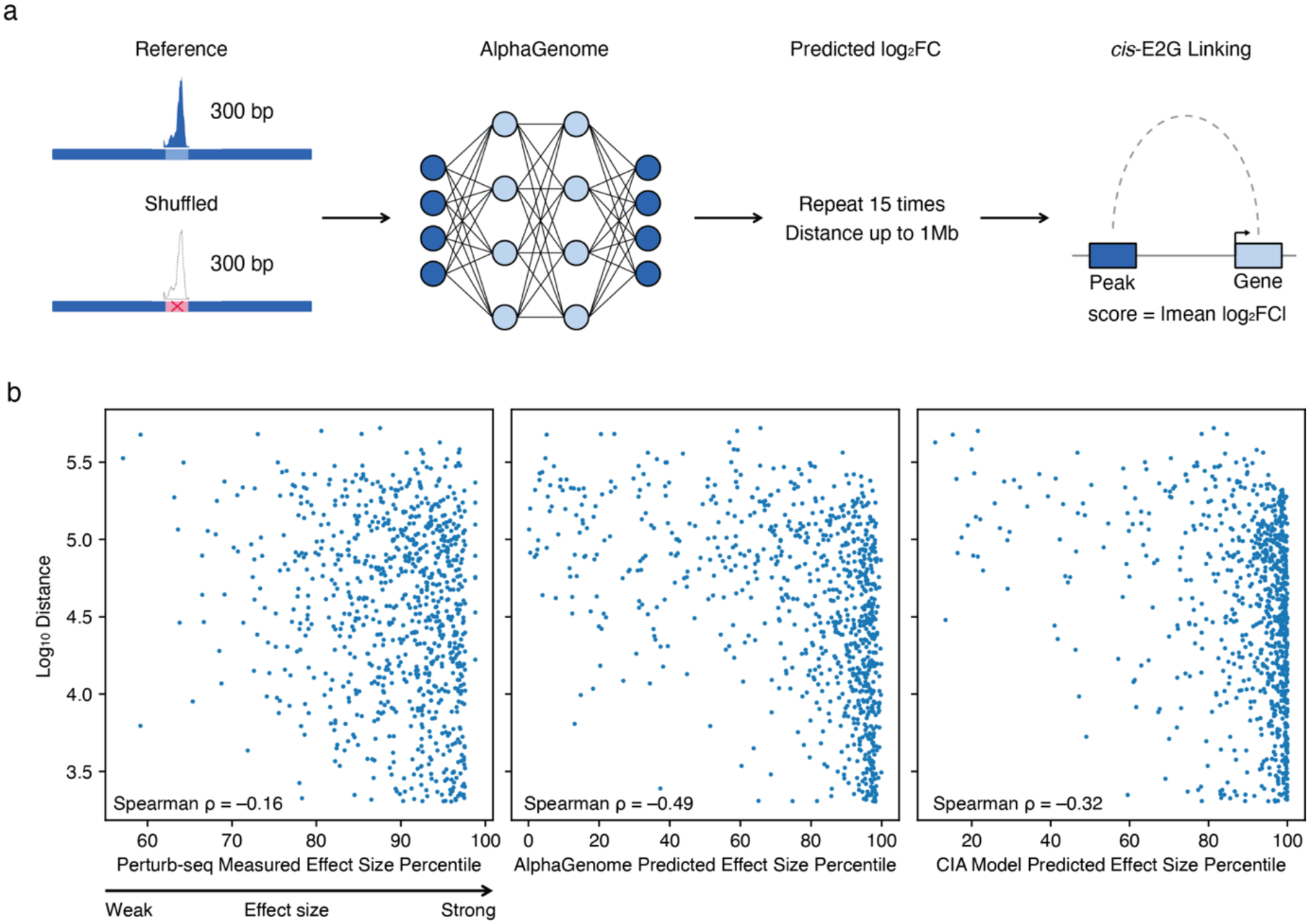
Benchmarking AlphaGenome for *cis*-E2G linking. a, Overview of retrieving AlphaGenome-predicted changes in gene expression after disrupting elements. Disruption is simulated by providing shuffled 300 bp sequences, and this process was repeated 15 times to produce a robust estimate of effect size. **b,** the strength of correlation between *cis*-E2G distance and effect sizes derived from experimental measurement, AlphaGenome prediction, and CIA prediction. The measured Z-score shows a weak correlation, while the predictions, especially those from AlphaGenome, are strongly biased by the distance between elements and genes.

**Extended Data Fig. 4.**
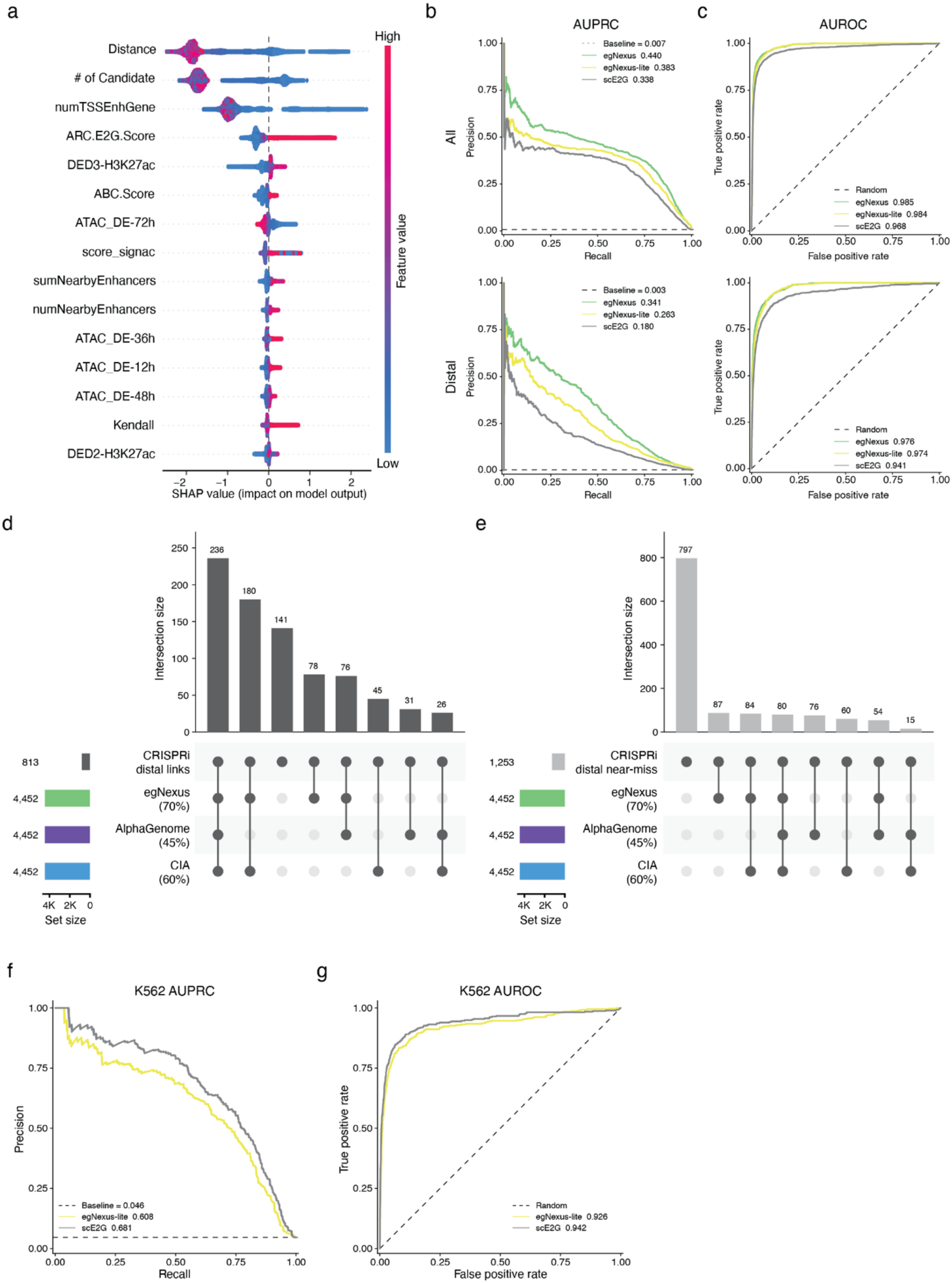
egNexus feature importance, performance, overlap with other predictors and transfer to K562. **a**, SHAP values of the 15 most important egNexus features, ranked by mean absolute SHAP value. **b**, Precision–recall (PR) curves on held-out chromosomes for all 249,517 labeled pairs scored by egNexus, egNexus-lite and scE2G (top) and the distal pairs among them (bottom). **c**, Receiver operating characteristic (ROC) curves for the same pairs. **d**, Overlap of distal CRISPRi *cis*-E2G links (n = 813) with distal egNexus predictions at 70% recall (4,452 pairs) and the same number of top-scoring AlphaGenome and CIA pairs. Percentages give the recall of distal *cis*-E2G links by each predictor. **e**, Overlap of distal near-missed CRISPRi pairs (−2.78138 < Z < −2 and Pinloop ≥ 0.1; n = 1,253) with the same prediction sets. Percentages give the recall of distal *cis*-E2G links, not of near-missed pairs. **f**, PR curves on the ENCODE K562 CRISPR benchmark for egNexus-lite, computed from K562 ISSAAC-seq multiome data, and scE2G (8,518 pairs scored by both). **g**, ROC curves for the same pairs.

**Extended Data Fig. 5.**
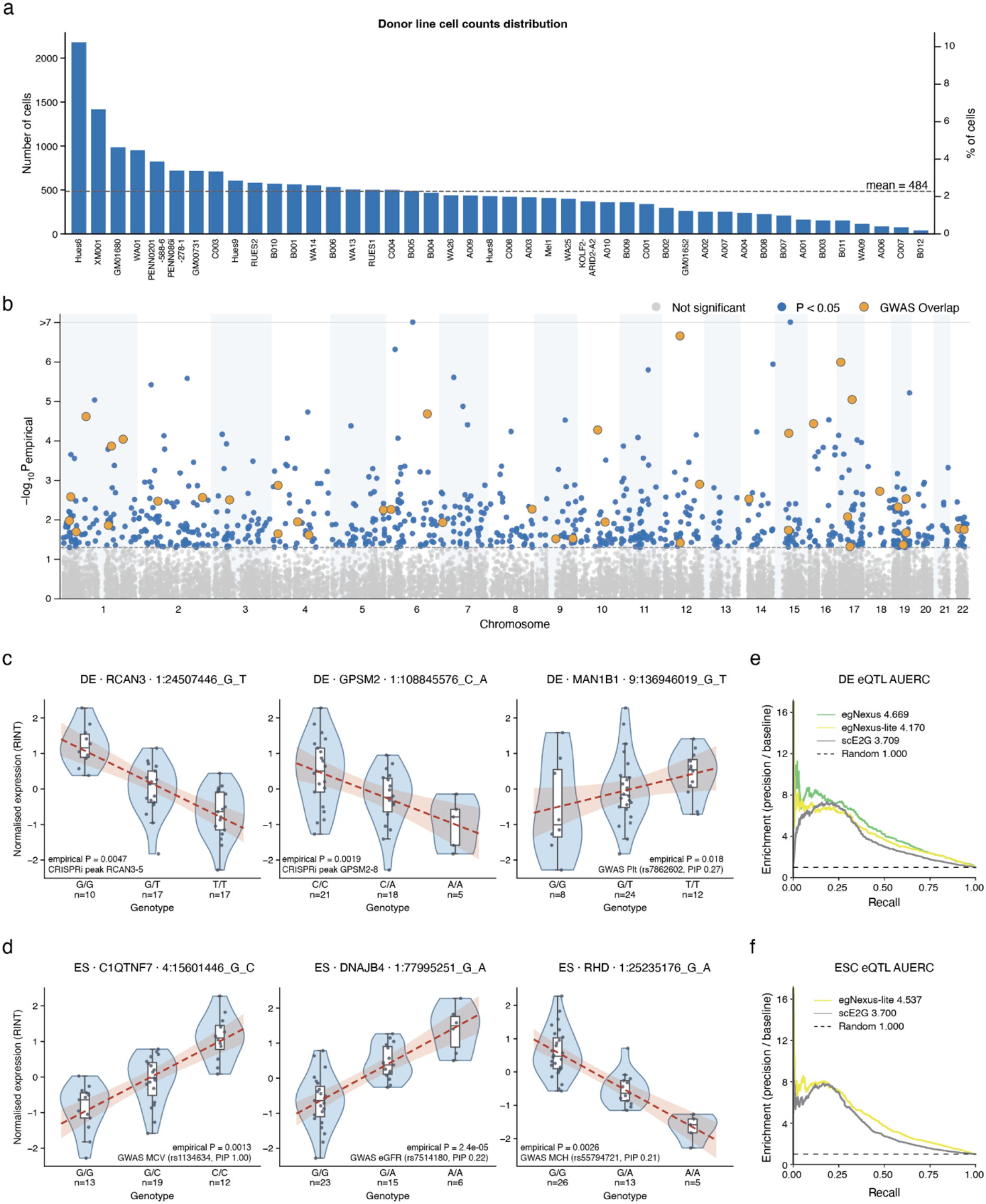
Village composition and additional eQTL results. **a**, Number of cells assigned to each of the 44 donor lines (n = 21,288 cells). **b**, *cis*-eQTL results at the ES stage; each dot is the lead variant of one gene. Blue, lead variant with nominal and permutation P < 0.05 (831 genes); orange, a P < 0.05 variant in a fine-mapped GWAS credible set (PIP > 0.2; 41 genes). Dashed line, P = 0.05; values above 7 are capped. **c**, Expression by genotype for three DE *cis*-eQTLs, with the overlapping CRISPRi hit element or GWAS credible-set variant (trait, rsID and PIP). Expression, rank-based inverse-normal transformed pseudobulk; boxes, median and interquartile range; dashed line and band, linear fit and 95% confidence interval; P, permutation P value. **d**, Expression by genotype for three ES *cis*-eQTLs, with the overlapping GWAS credible-set variant (trait, rsID and PIP). Expression, rank-based inverse-normal transformed pseudobulk; boxes, median and interquartile range; dashed line and band, linear fit and 95% confidence interval; P, permutation P value. **e**, Enrichment–recall curves for eQTL-supported element–gene pairs at the DE stage. **f**, Enrichment–recall curves for eQTL-supported element–gene pairs at the ES stage.

**Extended Data Fig. 6.**
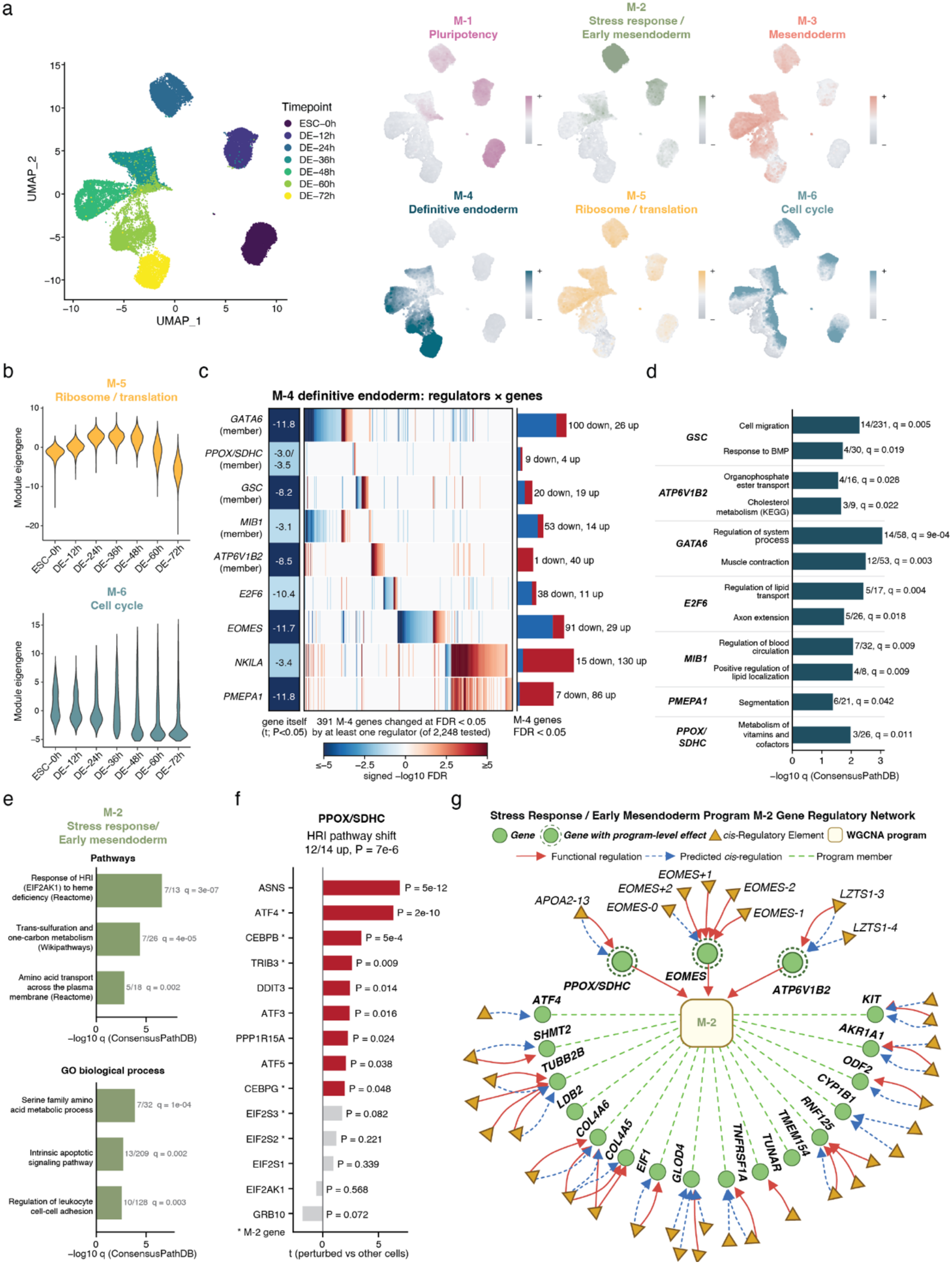
Gene programs, gene-level effects and pathways of program regulators, and the M-2 regulatory network. **a**, UMAP of the scRNA-seq time course colored by time point (left) and activity of the six programs (right). **b**, Module eigengenes of M-5 (ribosome/translation) and M-6 (cell cycle) across the time course. **c**, Effects of the nine M-4 regulators on individual M-4 genes. The heatmap shows the 391 M-4 genes changed at FDR < 0.05 by at least one regulator (of 2,248 tested); each gene is placed in the block of the regulator that changes it most. Genes knocked down in *cis* by a regulator’s own CREs are left out of the heatmap; the left column shows the change in the regulator gene itself. Bars on the right give the number of M-4 genes decreased and increased by each regulator. **d**, Pathways and GO biological process terms enriched among the M-4 genes changed by each regulator, against all 2,248 measured M-4 genes (ConsensusPathDB; q < 0.05). Bar labels give the number of changed genes in the term, the term size and q. **e**, Top pathways (top) and GO biological process terms (bottom) enriched in M-2, against the 10,440 genes used for network construction. Bar labels give the number of program genes in the term, the term size and q. **f**, Expression changes of the genes in the Reactome pathway “Response of EIF2AK1 (HRI) to heme deficiency” after *PPOX/SDHC* perturbation. Red bars, nominal P < 0.05. The panel title gives the number of pathway genes with increased expression and the P value of a one-sided Mann–Whitney test comparing them with all other genes. **g**, Regulatory network of the stress response/early mesendoderm program M-2 and its three regulators.

## Methods

### Ethics Statement

Experiments with hESCs and iPSCs were conducted per NIH guidelines and approved by the Tri-SCI Embryonic Stem Cell Research Oversight (ESCRO) Committee.

### Cell lines and culture conditions

idCas9-KRAB *SOX17^eGFP/+^* HUES8 hESCs, generated from the previous study^1^, were cultured on vitronectin-coated (Gibco; A14700) plates and maintained in Essential 8 (E8) medium (Gibco; A1517001). Cells were dissociated by 3-5 mins treatment with 0.5 mM EDTA in 1X DPBS without calcium and magnesium at room temperature. 10 μM ROCK inhibitor Y-27632 (Selleck Chemicals; S1049) was added into E8 medium for the first 24h after passage. The medium was changed every day. hESCs were passaged every 3-4 days depending on the cell growth speed and confluency. All cell lines were routinely tested by Memorial Sloan Kettering Cancer Center (MSKCC) Antibody & Bioresource Core Facility to confirm there was no mycoplasma contamination and by MSKCC Molecular Cytogenetics Core to confirm there were no karyotyping abnormalities.

### hESC definitive endoderm differentiation

DE differentiation was performed as previously described^1^. Cells were maintained in the logarithmic phase before seeding for DE differentiation with a recovery passage as follows. Please note that the cell numbers described below were optimized based on the growth of the HUES8 hESCs in our laboratory, and they may need to be adjusted for other hESC lines. hESCs were dissociated with 1X TrypLE Select (Gibco; 12563029) for 3 minutes at room temperature. Then TrypLE was removed, and cells were washed and resuspended in E8 medium with 10 μM ROCK inhibitor Y-27632. Cells were counted using Vi-CELL XR Cell Viability Analyzer (Beckman Coulter), and 2-3 million cells were seeded per 10-cm plate with E8 medium containing 10 μM ROCK inhibitor Y-27632. The E8 medium was refreshed daily, and the cell number should reach 10-12 million per 10-cm plate 2 days after seeding. hESCs after the recovery passage were collected and counted again as described above, and 1 million cells per well were seeded in a 6-well plate in E8 medium with 10 μM ROCK inhibitor Y-27632; and 18h later, hESCs were changed into fresh E8 medium. At 24h after seeding, hESCs should reach 2-2.4 million per well and be ready for differentiation. For DE differentiation, hESCs were first washed with 1X DPBS once and then cultured in 2.5 ml S1/2 differentiation medium daily as previously described^53,78^: cells were treated with 50 ng/ml Activin A (Bon-Opus Biosciences; C687-1mg) for three days, and 5 µM CHIR99021 (TOCRIS; 4423) for the first day.

### RNA-seq analysis

ATAC peaks targeted with gRNA flanking upregulated DE genes were selected from RNA-seq data from the previous study^1^. We followed the ENCODE RNA-seq processing pipeline, aligning reads to hg38 with STAR_2.5.1b and parameters “--outFilterMultimapNmax 20 --alignSJoverhangMin 8 --alignSJDBoverhangMin 1 --outFilterMismatchNmax 999 --outFilterMismatchNoverReadLmax 0.04 --alignIntronMin 20 --alignIntronMax 1000000 --alignMatesGapMax 1000000”. Transcripts were quantified with RSEM v1.2.23.

### ATAC-seq analysis

ATAC-seq analysis was performed as previously described^79^ with minor modifications. Paired-end reads were mapped to hg38 with bowtie2 version 2.2.5 using default parameters, duplicate reads were removed with picard version 2.23.3, and peaks were called using macs2 version 2.2.7.1 and parameters “macs2 callpeak --nomodel -g hs”. gkm-SVM (R package version 0.82.0 with L=11, k=7, d=3 and truncated filter) was run on the top 10000 300 bp distal peaks (>2 Kb from TSS) and five independent GC and repeat matched negative sequence sets following previous studies^13,80–82^. The five replicate gkm-weight vectors were averaged, and motifs were extracted using gkm-PWM^83^.

### gRNA design of DE CRE CRISPRi Perturb-seq screen

We selected 860 genes with expression 2-fold greater at DE-48h compared to ESC (not including DE core TFs). 10614 ATAC peaks (including promoters) at DE-48h flanking 250 Kb up/down stream of the selected genes TSS were selected for further gRNA design. A maximum of 4 specific gRNAs were selected for each ATAC peak by using GuideScan^84^. All gRNAs have 0MM=0, 1MM=0 and 2MM+3MM<50. We further added 66 gRNAs targeting validated core enhancers and promoters of *EOMES, MIXL1, GATA6, SOX17*, as well as 1,100 gRNAs targeting safe harbor loci^85^ as positive and negative controls, respectively. In total, 37929 gRNAs were selected as the DE enhancer CRISPRi Perturb-seq screen library. gRNA sequences of the library are listed in **Supplementary Table 1**.

### Oligo synthesis and library cloning

The DE enhancer CRISPRi Perturb-seq screen plasmid library was performed as previously described^1^ with minor modifications. gRNA oligos were synthesized on-Chip (Agilent). Synthesized oligos were amplified and restriction cloned into LentiGuide-10X-CS1-3’-puro (Addgene; 212011) by the MSKCC Gene Editing & Screening Core Facility. The cloned plasmid library was PCR amplified to incorporate adapters for NGS. Samples were purified and sequenced using the Illumina HiSeq 2500 platform. FASTQ files were clipped by position, and reads were mapped back to the reference library file to show relative abundance of reads per gRNA. Reads within each sample were normalized to the total number of mapped reads and library size. The overall representation of the library was charted over a one-log fold change to evaluate if any gRNA was over- or under-represented in the final library. Primers used for PCR are listed in **Supplementary Table 2**.

### Lentiviral library generation

The DE enhancer CRISPRi Perturb-seq lentiviral library generation was performed as previously described^1^ with minor modifications. Briefly, a total of 13.6 μg DE enhancer CRISPRi Perturb-seq screen library plasmids with 5.44 μg lentiviral packaging vector psPAX2 and 1.36 μg vesicular stomatitis virus G (VSV-G) envelope-expressing plasmid pMD2.G (Addgene; 12260 and 12259) were transfected with the JetPRIME (VMR; 89137972) reagent into 293T cells to produce the lentivirus. Fresh medium was changed 24h after transfection, and viral supernatant was collected and filtered 72h after transfection for concentration.

### Lentiviral library concentration

1X DE enhancer CRISPRi Perturb-seq screen lentiviral library was first generated as described above. 100 ml of 1X lentiviral library were then transferred into Ultra-Clear Tubes (Beckman Coulter; NC9146666) for concentration under 25,000 rcf at 4°C for 90 minutes. Supernatant was gently removed after centrifugation. 2 ml DPBS was used to resuspend the virus to generate 50-fold concentrated DE enhancer CRISPRi Perturb-seq screen lentiviral library.

### DE CRE CRISPRi Perturb-seq screen

We aimed for a ∼100-fold coverage per gRNA for the DE enhancer CRISPRi Perturb-seq screen. 1.2 million idCas9-KRAB *SOX17^eGFP/+^* HUES8 hESCs were infected with 20μl of the 50-fold concentrated DE enhancer CRISPRi Perturb-seq screen lentiviral library at an average MOI of 15 on Day 0 in 6-well plates (100K cells per well). A total of 6 μg/ml protamine sulfate per plate was added during the first 24h of infection to improve the infection efficiency. One day after infection (Day 1), cells were treated with 2 μg/ml doxycycline to induce dCas9-KRAB expression, which continues till the end of the screen at DE-48h. Infected cells were selected with 1 μg/ml puromycin from Day 2 to Day 4 and harvested on Day 5 for recovery passage. 2 days after recovery passage, 6 million cells were collected and seeded into 6-well plates for DE differentiation as described above. 48h after differentiation, cells were harvested for single-cell Perturb-seq experiments with targeted collection of 200K cells using 10 reactions. Single-cell 3′ RNA-seq libraries and gRNA feature barcode libraries were generated with 10x Genomics Chromium Single Cell 3′ Reagent Kit v.3.1 (Dual Index) with Feature Barcode Technology for CRISPR Screening following the manufacturer’s guidelines. The libraries were sequenced on the NovaSeq 6000 platform following the manufacturer’s guidelines.

### DE CRE CRISPRi Perturb-seq screen data analysis

Chromium v3 analysis software Cell Ranger (Version 7.0.1) was run using “cellranger count” with feature barcode library alignment. Cells from all 10 reactions were combined, and cells with too few (<8%, potential empty cells) or too many (>92% potential doublets) total transcript counts were filtered out. Cells passing these filters had total transcript counts between 10063 and 44855 gene counts/cell, and n=177358 cells were kept and 33775 cells were removed by the total transcript count filter. The expression change (gRNA vs. no gRNA) was calculated for n=13821 genes with at least 10000 total transcript counts across all n=177358 cells. A gRNA was detected as present if it had ≥10 gRNA UMI counts in a cell. Cells with more than 20 distinct gRNAs were removed, as these had unreliable effects across cells.

Average fold changes were calculated for each gene in the cells with a gRNA in a given element, so the average-fold-change is for a gRNA-element-pair comparing cells with the gRNA to cells without the gRNA. The distribution of this average fold-change is highly non-normal and depends on the number of cells detected with gRNAs targeting the element (n) and the expression level of the gene.

### Statistical modeling of significant *cis*-E2G links

The statistical significance of observing a small (<1) or large (>1) fold change in expression for gRNAs mapping to each element depends strongly on both the gene expression level and the number of cells (*n*) which were detected with the gRNA. At each *n*, the distribution of fold-change can be fit quite well with a negative binomial (NB) distribution with an *n*-dependent variance: 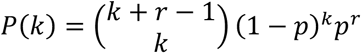.

Because gene counts are discrete, fold change is non-integer, but discrete. We have to fit the parameters *r* and *p* ∈ (0,1), and how they depend on *n*. The observed variance in fold-change depends very smoothly on *n*, and is well fit by 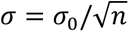, so we can estimate the variance for each gene using all *cis*-E2G pairs, and thus find how *σ*_0_ depends on gene expression level. (Examples shown in Supplementary Note.)

Having determined *σ*_0_, the NB distribution was fit for each *cis*-E2G pair by choosing parameters *p* and *r* of the NB distribution to match the σ and mean expression for that gene (fold-change of 1). Then the NB p-value was calculated (for deviations from fold-change of 1) from the NB cumulative distribution function for the observed mean fold-change for each *cis*-E2G pair. We then map that p-value to the equivalent Z-score value for a normal distribution with the same p-value. Finally, we observed that some cells had unusually large expression of a particular gene, which leads to all gRNAs in that cell having outlier large positive fold-change, so we removed *cis*-E2G pairs for 804 cells (out of 2.9 X 10^9^ *cis*-E2G pairs) with very high expression (NB *p* < 10^−15^), only for the high expression *cis*-E2G pair. The complete analysis results are listed in **Supplementary Table 3.** Throughout, a *cis*-E2G pair meeting the significance criteria (Z-score ≤ −2.78138 with Pinloop ≥ 0.1) is referred to as a link; a CRE belonging to at least one link is a hit element, and tested peaks belonging to no link are non-hit elements.

### DE enhancer CRISPRi Perturb-seq screen hit elements validation

Selected gRNAs for each hit element were cloned into LentiGuide-10X-CS1-3’-puro (Addgene; 212011) for single perturbations. 1.36 μg LentiGuide-10X-CS1-3’-puro, 0.1 μg pMD2.G, and 0.4 μg psPAX2 plasmids (Addgene; 12260 and 12259) were transfected with the JetPRIME (VMR; 89137972) reagent into 293T cells to pack lentiviruses. Viral supernatant was made and collected as described above. idCas9-KRAB SOX17^eGFP/+^ HUES8 hESCs were then infected with viruses containing different gRNAs individually following the same process as described above for the screen. One day after infection (Day 1), cells were treated with 2 μg/ml doxycycline to induce dCas9-KRAB expression, which continues till the end of the experiment (DE-36h or DE-72h). Infected cells were selected with 1 μg/ml puromycin from Day 2 to Day 4 and harvested on Day 5 for recovery passage and followed by DE differentiation described above. Cells were collected at 48h for RT-qPCR. gRNA sequences selected from the core enhancer validation are listed in **Supplementary Table 4**.

### RNA isolation, reverse transcription, and RT-qPCR

RNA isolation, reverse transcription, and RT-qPCR were performed as previously described^1^ with minor modifications. Total RNA was extracted using Quick-RNA MiniPrep kits (ZYMO Research; R1055) following the manufacturer’s guidelines. cDNA was produced by using High Capacity cDNA Reverse Transcription Kit (Applied Biosystems; 4368817) with 2 μg of total RNA per reaction measured by Nanodrop 2000 (Thermo). RT-qPCR reaction was performed with SYBR Green Master mix (Applied Biosystems; A25742) in the 7500 or QuantStudio 6 Flex Real-Time PCR system (Applied Biosystems). GAPDH was used as an internal control. Primers used in RT-qPCR are listed in **Supplementary Table 2**.

### ChIP-seq/ChIA-PET analysis

ChIP-seq/ChIA-PET analysis was performed as previously described^1^ with minor modifications. Paired-end reads were mapped to hg38 with bowtie2 version 2.2.5 using default parameters, and peaks were called using macs2 version 2.2.7.1 using parameters “macs2 callpeak --nomodel -g hs”. Processed ChIA-PET bedpe files for K562, GM12878^81^, H1, and HUVEC^9^ were downloaded from encodeproject.org.

### Motif enrichment analysis

Significant *cis*-E2G links were divided into proximal or distal groups, based on whether pairs were 2 Kb apart. For each group, the accessible peaks were deduplicated, and an equal-sized set of GC-content- and repeat-fraction-matched random genomic sequences was sampled. LS-GKM^81,86^ (version 0.1.2 with *l* = 11, *k* = 7, *d* = 3 and truncated filter) was used to learn sequence features between accessible peaks and random sequences. 5-fold cross-validation was used to evaluate model predictive power. To avoid data leakage, folds were split along chromosomes, such that each set had roughly equal total number of nucleotides. gkmPWM (*l* = 11, *k* =7, and motif number = 25) was then used to extract non-redundant motifs. The 2024 JASPAR Core vertebrate redundant motif collection was used as the known motif library^87^.

### Analysis pipeline using DE CRE CRISPRi Perturb-seq screen data to evaluate AlphaGenome Model and CIA Model performance

AlphaGenome predictions were retrieved from the RNA-seq variant effect scorer through the official API. For each queried accessible peak, we supplied two sequences. One is the reference sequence centered on the 300 bp accessible peak, and the other permutated the 300 bp sequence to simulate disruption of the element. The raw score, reported by the total RNA-seq on the endodermal cell track, was taken as the predicted effect on genes. The final predicted score took the average of the scores reported across 15 runs of random shuffling.

For each *cis*-E2G pair, the CIA score was computed as the product of the Pinloop score between the pair and the H3K27ac signal at the peak. The H3K27ac signal was collected on Day 3 of the embryonic stem cell differentiation into definitive endoderm. To fairly compare the Perturb-seq measurement, the CIA model, and the AlphaGenome, we subsetted the *cis*-E2G pairs to those for which AlphaGenome provided a prediction.

Distances between *cis*-E2G pairs were annotated using GENCODE v46^88^. Pairs were split into proximal and distal groups based on whether they were within 2 Kb of each other. Hit links were then stratified into 3 equal-size sets: low, medium, and high effects, and the distribution of measured and predicted scores was compared. Because this is a CRISPRi experiment, the measured effect size was negative. AlphaGenome predictions reflected decreased gene expression levels. The CIA scores were strictly non-negative and, thus, to ease visual comparison, we multiplied all scores by -1/1000.

To fairly assess the distance preference of the predictors, we took the top 1,770 pairs, ranked by the prediction strength, from each model. We considered these pairs to be significant hit links called by the models. Then, we compared the fraction of them that were proximal. We also compared them at finer distance resolution. *cis*-E2G pairs were binned by their distances, and within each bin, we computed the fraction of pairs that each predictor deemed significant hit links.

When comparing predictive power (**Fig. 4f-g**) between the CIA and the AlphaGenome, we considered all pairs with a Z-score below -2.78138 significant, dropping the Pinloop criteria to ensure a fair comparison. Because the *cis*-E2G pairs that failed to meet the significance threshold were not necessarily true non-regulating pairs, we computed enrichment by dividing precision by the baseline, which was the fraction of positive hit links of the total pair counts. Full evaluation results are listed in **Supplementary Table 5.**

### snMultime of ESC and DE-48h

ESC and DE-48h cells are harvested for nuclei isolation with the 10x Genomics protocol CG000365. Isolated nuclei were loaded for snMultiome with a targeted collection of 7000 nuclei per sample. snMultiome libraries were generated with 10x Genomics Chromium Next GEM Single Cell Multiome ATAC + Gene Expression v1. following the manufacturer’s guidelines using 10x chromium controller firmware v5.0. The libraries were sequenced on NovaSeq 6000 platform following the manufacturer’s guidelines.

### Development of egNexus Model

#### Overview

egNexus is a gradient-boosted tree classifier that scores candidate *cis*-E2G pairs in DE and is trained on *cis*-E2G links from the DE CRE CRISPRi Perturb-seq screen. Existing supervised models are trained in one system and evaluated in another: scE2G is trained on CRISPR data from K562 cells and evaluated in other cell types and on eQTL and GWAS data, and pgBoost^43^ is trained on GTEx eQTLs with features from blood and immune multiome data and evaluated on CRISPR data from K562 cells. Cell type and data modality therefore change together, and their effects on performance cannot be separated. Because our screen, snMultiome and village eQTL data were all generated in DE, egNexus was trained and evaluated in DE and then evaluated with one factor changed at a time: modality (DE eQTLs), cell type (K562 CRISPR) or both (ES eQTLs) (**Table 1**).

**Table 1.** Evaluation settings relative to egNexus training (DE, CRISPRi).

| **Evaluation** | **Cell system** | **Modality** | **Models** | **Figures** |
|---|---|---|---|---|
| DE CRISPRi, held-out chromosomes | Same (DE) | Same (CRISPRi) | egNexus, egNexus-lite | Fig. 5b–e; Extended Data Fig. 4b–e |
| DE village eQTL | Same (DE) | Different (genetic variation) | egNexus, egNexus-lite | Fig. 6c; Extended Data Fig. 5e |
| ES village eQTL | Different (ES) | Different (genetic variation) | egNexus-lite | Fig. 6d; Extended Data Fig. 5f |
| K562 CRISPR benchmark | Different (K562) | Same (CRISPRi) | egNexus-lite | Extended Data Fig. 4f,g |

**Table 2.** egNexus features. egNexus uses all 35 features; egNexus-lite uses the 21 snMultiome features.

| **Feature** | **Source** | **egNexus** | **egNexus-lite** |
|---|---|---|---|
| distance | DE snMultiome (scE2G pipeline) | ✓ | ✓ |
| normalized_atac_prom | DE snMultiome (scE2G pipeline) | ✓ | ✓ |
| ABC.Score | DE snMultiome (scE2G pipeline) | ✓ | ✓ |
| ABC.Score.Numerator | DE snMultiome (scE2G pipeline) | ✓ | ✓ |
| numCandidateEnhGene | DE snMultiome (scE2G pipeline) | ✓ | ✓ |
| sumNearbyEnhancers | DE snMultiome (scE2G pipeline) | ✓ | ✓ |
| numTSSEnhGene | DE snMultiome (scE2G pipeline) | ✓ | ✓ |
| numNearbyEnhancers | DE snMultiome (scE2G pipeline) | ✓ | ✓ |
| Kendall | DE snMultiome (scE2G pipeline) | ✓ | ✓ |
| is_ubiquitous_uniform | DE snMultiome (scE2G pipeline) | ✓ | ✓ |
| powerlaw_contact | DE snMultiome (scE2G pipeline) | ✓ | ✓ |
| powerlaw.Score.Numerator | DE snMultiome (scE2G pipeline) | ✓ | ✓ |
| powerlaw.Score | DE snMultiome (scE2G pipeline) | ✓ | ✓ |
| ARC.E2G.Score | DE snMultiome (scE2G pipeline) | ✓ | ✓ |
| activity_base | DE snMultiome (scE2G pipeline) | ✓ | ✓ |
| normalized_atac_enh | DE snMultiome (scE2G pipeline) | ✓ | ✓ |
| TargetGenePromoterActivityQuantile | DE snMultiome (scE2G pipeline) | ✓ | ✓ |
| sig_signac | DE snMultiome (pgBoost pipeline) | ✓ | ✓ |
| score_signac | DE snMultiome (pgBoost pipeline) | ✓ | ✓ |
| sig_archr | DE snMultiome (pgBoost pipeline) | ✓ | ✓ |
| Score_archr | DE snMultiome (pgBoost pipeline) | ✓ | ✓ |
| ATAC_DE-12h | Bulk ATAC-seq | ✓ |  |
| ATAC_DE-24h | Bulk ATAC-seq | ✓ |  |
| ATAC_DE-36h | Bulk ATAC-seq | ✓ |  |
| ATAC_DE-48h | Bulk ATAC-seq | ✓ |  |
| ATAC_DE-60h | Bulk ATAC-seq | ✓ |  |
| ATAC_DE-72h | Bulk ATAC-seq | ✓ |  |
| DED1-EOMES | ChIP-seq | ✓ |  |
| DED1-GATA6 | ChIP-seq | ✓ |  |
| DED1-H3K27ac | ChIP-seq | ✓ |  |
| DED2-EOMES | ChIP-seq | ✓ |  |
| DED2-GATA6 | ChIP-seq | ✓ |  |
| DED2-H3K27ac | ChIP-seq | ✓ |  |
| DED2-SOX17 | ChIP-seq | ✓ |  |
| DED3-H3K27ac | ChIP-seq | ✓ |  |

***Model:*** egNexus was implemented with XGBoost^89^. With K trees and learning rate η, the score of pair i is:

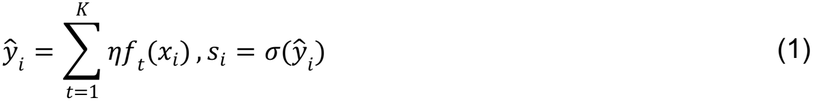

where f_t is the t-th regression tree and σ(z)=1/(1+e^(-z)) is the logistic function. At iteration t, tree f_t is fitted to minimize:

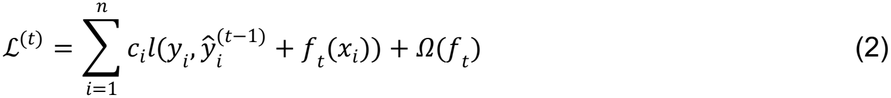

over the n training pairs, where l is the logistic loss and c_i equals c_+ for positive pairs and 1 for negative pairs. The regularization term is:

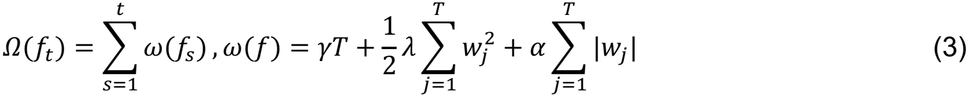

where T is the number of leaves, w_j are the leaf values, γ is the minimum loss reduction required for a split, and λ and α are L2 and L1 penalties. These parameters, together with tree depth, minimum leaf weight and per-tree subsampling of pairs and features, were selected with Optuna^90^ (100 trials) by maximizing out-of-fold AUPRC in 5-fold cross-validation grouped by chromosome, with K set by early stopping (**Table 3**).

**Table 3.** Hyperparameter search space and selected values. Hyperparameters were selected with Optuna (100 trials) by maximizing pooled out-of-fold AUPRC in 5-fold cross-validation grouped by chromosome.

| **Hyperparameter** | **Symbol** | **Search space** | **egNexus** | **egNexus-lite** |
|---|---|---|---|---|
| Learning rate | *η* | log-uniform (0.01 to 0.3) | 0.0537 | 0.212 |
| Number of trees | *K* | early stopping (patience 50, maximum 3,000) | 180 | 43 |
| Maximum depth | *d* | integer (3 to 10) | 4 | 3 |
| Minimum leaf Hessian sum | *m* | integer (1 to 15) | 11 | 10 |
| Leaf penalty | *γ* | uniform (0 to 5) | 1.12 | 3.30 |
| L2 penalty | *λ* | log-uniform (10<sup>−8</sup> to 10) | 3.60 × 10<sup>−3</sup> | 2.40 × 10<sup>−5</sup> |
| L1 penalty | *α* | log-uniform (10<sup>−8</sup> to 10) | 4.06 × 10<sup>−8</sup> | 1.12 × 10<sup>−7</sup> |
| Row subsampling | – | uniform (0.5 to 1) | 0.717 | 0.925 |
| Feature subsampling | – | uniform (0.5 to 1) | 0.687 | 0.630 |
| Positive-class weight | *c*<sub>+</sub> | log-uniform (1 to 281.5) | 1.53 | 3.09 |
| Cross-validated AUPRC | – | – | 0.440 | 0.383 |

#### Prediction

For each autosome c, five models with random seeds r=1,…,5 were trained on the other 21 autosomes, and each pair on c was scored as:

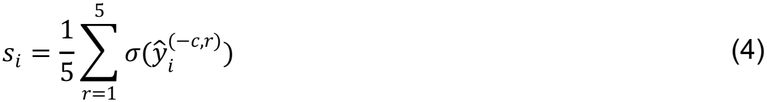

Binarized links were defined by the highest threshold recovering 70% of positive pairs on held-out chromosomes:

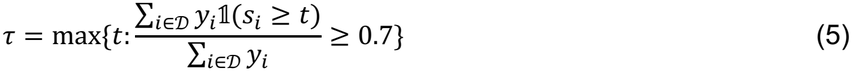

giving τ=0.264 for egNexus and τ=0.366 for egNexus-lite. egNexus-lite was trained in the same way using only the 21 snMultiome features, and was applied to ES and K562 cells by computing these features from their multiome data. Feature importance was measured as the mean absolute SHAP value^91^ (**Extended Data Fig. 4a**).

#### Evaluation

At a score threshold t, with predicted pairs defined as those with s_i≥t:

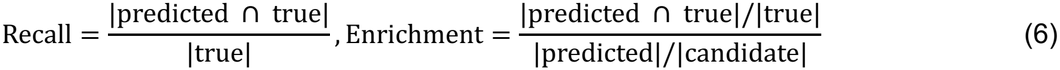

AUERC^43^ is the area under the enrichment–recall curve; AUPRC and AUROC were computed with scikit-learn^92^. In DE, egNexus was compared with scE2G^47^, AlphaGenome^48^ and CIA^1^ using held-out predictions; comparisons including AlphaGenome used labels rebuilt on the pairs it scored (86,726 pairs). Distal pairs were defined as those > 2 Kb from the TSS. In the village eQTL evaluations, a pair was positive if a variant in its element had nominal and permutation P < 0.05 for that gene, and negative if the element contained tested variants for that gene but none passed. In K562, egNexus-lite (computed from ISSAAC-seq multiome data^60^) and scE2G were evaluated on the ENCODE CRISPR benchmark^21^. Analyses were performed in Python 3.11 with XGBoost 3.2.0, Optuna 4.8.0 and scikit-learn 1.8.0. Full evaluation results are listed in Supplementary Table 6 (DE CRE Perturb-seq) and Supplementary Table 7 (K562).

### Comparative assessment of egNexus against scE2G and pgBoost

We propose the egNexus model as an alternative to scE2G and pgBoost models of *cis-*E2G maps from 10x multiome data. scE2G uses a rich feature set comprising cell-type-level Activity-By-Contact (ABC) scores and ARC-E2G scores mapping the ATAC peaks to genes, TSS distance and Hi-C powerlaw approximation to link enhancers to genes, Kendall’s tau of *cis*-E2G correlation and is trained on K562 CRISPRi data harmonized across multiple sources^25,26,29^. pgBoost uses a complementary feature set of *cis*-E2G links from multiple methods - Signac^44^, ArchR^42^, SCENT^45^ and Cicero^93^, as well as genomic distance to TSS and is trained on fine-mapped eQTL data from GTEx tissues. egNexus feature set consists of the scE2G feature set, Signac and ArchR *cis*-E2G links from pgBoost, and additional enhancer-level features from separate bulk ChiP-seq and ATAC-seq from the same system. We dropped Cicero as it had limited improvement on Signac and ArchR^43^, and also SCENT as the latter was computationally expensive to train at scale on the multiome data across stages. The performance of egNexus in terms of AUPRC on held-out CRISPRi data improves from 0.383 to 0.440 when adding the bulk ATAC and ChiP-seq data highlighting the importance of matched system bulk 1D chromatin maps on top of single-cell multiome maps. egNexus also uses a XGBoost gradient boosting classification model, similar to the pgBoost model, instead of the logistic regression model used by scE2G. We show that the use of a gradient boosting model improves the AUPRC on held-out CRISPRi data from 0.410 to 0.440, reflecting the importance of nonlinear feature interactions captured by the gradient boosting model compared to logistic regression.

For both these models, besides the held out data within the same cell system, they are benchmarked using QTL, GWAS and CRISPR datasets from other tissue systems. Here, we leverage the village QTL data from the same DE stage to benchmark egNexus using a complementary data modality within the same system. Adding a binary feature marking pairs whose element (±350 bp) contains a DE *cis*-eQTL variant for the same gene (nominal and permutation P < 0.05) did not improve held-out performance on CRISPRi data (AUPRC 0.442 vs 0.440; AUROC 0.985 for both). This is not surprising as the village QTL data over < 50 lines are underpowered for training models and are better suited for use as an independent validation modality. We also use the embryonic stem cell (ES) stage and K562 multiome datasets to benchmark against available eQTL and CRISPRi data respectively. This was a primary motivation to assess whether a trained model in one cell system aligns better across data modalities than a model trained in a different cell system, which is what egNexus shows. Also, egNexus shows that while there is a high overall predictive power in predicting CRISPRi *cis*-E2G links in DE and K562 enhancer CRISPR screens by training the model on a complementary system - K562 and DE respectively, there is still some gap in predictive power, likely reflecting assay or protocol specific biases and to some extent biological differences such as high levels of aneuploidy and copy number alterations in K562^30^. We also see that ES stage being specific to DE, eQTL data from ES stage aligned better with DE CRISPR-trained model compared to K562, which can also highlight differences in multiome data processing between the ES and DE stages compared to K562. It therefore highlights models trained on one cell type and one modality may not be perfectly generalizable to other cell types and data modalities - and differences in underlying biology and technical protocols may affect this out-of-system predictive potential of these methods.

### hPSC village construction and eQTL screen

A total of 45 human pluripotent stem cell (hPSC) lines were thawed and maintained in E8 medium as described above. Each cell line was passaged twice before pooling. Once all 45 hPSC lines exhibited comparable growth and cell quality, 1 × 10⁶ cells from each line were combined to generate a pooled “village” population. The pooled village cells were seeded at a density of 0.75 × 10⁵ cells/cm² on Matrigel-coated plates (Corning; 354253) in E8 medium supplemented with 10 μM Y-27632. After 48 h, the cells were washed once with DPBS and differentiated to DE as described above. The pooled village cells at the ES and DE-72h stages were dissociated into single-cell suspensions, collected, and cryopreserved in Bambanker cell freezing medium (Fujifilm; 302-14681). Cell lines information are listed in **Supplementary Table 8.**

### hPSC village scRNA-seq data generation and processing

On the day of scRNA-seq library preparation, frozen cells were thawed at 37°C, resuspended in PBS containing 2% BSA and then incubated with Live/Dead Fixable Violet Dead cell stain (Invitrogen; L34955) in FACS buffer for 15 minutes at room temperature. Live cells were sorted by FACS and loaded onto the Chromium Controller with a targeted collection of 30,000 cells per reaction (10x Genomics Chromium Single Cell 3′ Reagent Kit v3.1 User Guide). cDNA and sequencing libraries were prepared according to the manufacturer’s instructions and sequenced on NovaSeq 6000 platform. FASTQ files were aligned to the refdata-gex-GRCh38-2024-A reference genome using cellranger count (Cell Ranger v8.0.0). Samples were merged using cellranger aggr. Cells were filtered based on the following quality-control criteria: nCount_RNA ≥ 200, nFeature_RNA ≥ 200, and mitochondrial RNA content (percent_mito) ≤ 20%. Doublets were identified using scDblFinder v1.10.0. Dimensionality reduction and clustering were performed with Seurat v5.1.0.

### Whole-genome sequencing and joint variant calling

To build a donor genotype reference panel for the iPSC/ESC village experiment, we used existing whole-genome sequencing (WGS) data for 11 cell lines. We sequenced the remaining 34e cell lines, targeting approximately 30X coverage. Of the 11 previously sequenced lines, data for 10 were obtained from Terra.bio in VCF format. The WGS data for KOLF2.2J came from The Jackson Laboratory (JAX).

For the newly sequenced lines, paired-end reads from each lane were trimmed and filtered with fastp (v0.23.4) and aligned to the GRCh38 no-alt analysis set (GCA_000001405.15) with BWA-MEM2 (v2.2.1). We used the same read-group sample name across lanes for each cell line. Lane-level alignments were coordinate-sorted with SAMtools (v1.20) and merged by cell line with Sambamba (v1.0.0). We used elPrep (v5.1.3) to mark duplicates and recalibrate base quality scores, with dbSNP build 138 and the Mills and 1000 Genomes gold-standard indel set as known sites. We then generated a gVCF for each newly sequenced line using elPrep’s HaplotypeCaller implementation in reference-confidence mode.

We jointly genotyped the resulting per-line gVCFs by chromosome over the GRCh38 WGS calling intervals from the GATK resource bundle, using GenomicsDBImport and GenotypeGVCFs in GATK (v4.5.0.0). The resulting chromosome-level VCFs were combined with MergeVcfs. Variant quality score recalibration (VQSR) was applied separately to SNPs and indels with VariantRecalibrator and ApplyVQSR, using a 99.0% truth-sensitivity threshold for each. With BCFtools (v1.20), we normalized variants against the reference, split multiallelic records, and removed monomorphic sites and records explicitly flagged as failing a filter. We also excluded sites in segmental duplications or low-complexity simple repeats defined by UCSC Genome Browser tracks.

Genotype filtering was performed with a custom Python script using pysam. We masked genotypes with total allelic depth below 10 or with an alternate-allele read fraction above 0.10 for homozygous-reference calls, below 0.90 for homozygous-alternate calls, or outside 0.25–0.75 for heterozygous calls. We retained sites at which more than half of the cell lines passed the genotype filters and excluded sites with a Hardy–Weinberg equilibrium test *P* value below 0.001 (VCFtools v0.1.16). Only genotypes for the cell lines included in the village were used as the reference for demultiplexing the pooled single-cell RNA-seq data.

Of the 45 cell lines pooled into the village, WGS for 11 lines (RUES1, RUES2, WA01-H1, WA09-H9, WA13, WA14, WA25, WA26, WA27, Mel-1, KOLF2.2J) was already available rather than newly generated; the remaining 34 lines were sequenced for this study. Pre-existing WGS was sourced from the Broad Institute’s Terra.bio platform (Eggan lab workspaces); this provenance (per-sample QC, CRAM/CRAI paths, Terra workspace links) is tracked in huangfulab/Terra-bio-archive-information.

### eQTL mapping and analysis

#### Donor assignment

Cells passing quality control were assigned to donor lines with cellsnp-lite^94^ and vireo^95^ using whole-genome sequencing genotypes, and cells called as doublets or left unassigned were removed. Line WA27 was not detected, leaving 44 lines and 21,288 singlets at the DE stage, of which 18,799 passed all filters and 26,595 singlets at the ES stage, of which 23,219 passing filters.

#### Expression and genotypes

For each stage, counts were summed across the cells of each line (all lines had at least 10 cells), filtered with edgeR^96^ filterByExpr (minimum count 5, minimum total count 10, minimum proportion 0.4), TMM-normalized, converted to log2 counts per million and rank-based inverse-normal transformed across lines (12,896 genes at the DE stage). Autosomal variants were filtered with PLINK^97^ (missingness < 5%, minor allele frequency ≥ 5%, Hardy–Weinberg P ≥ 10⁻⁶), retaining 6,385,317 variants. A kinship matrix was estimated with KING^98^ from LD-pruned variants (r² < 0.2).

### Association testing

*cis*-eQTLs were mapped with limixQTL^33,61,62^ for each gene g and variant v within 250 Kb of the gene body, using the linear mixed model:

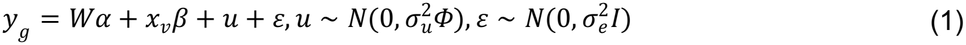

where y_g is the transformed expression across lines, W contains an intercept and five expression and five genotype principal components, x_v is the genotype dosage with effect β, and u is a random effect with covariance proportional to the kinship matrix Φ. The effect β was tested with a likelihood-ratio test, and gene-level permutation P values were obtained from 1,000 genotype permutations by fitting a beta distribution to the minimum P values. Genes with Storey’s^99^ q < 0.1 on their lead variant were called eGenes, and variant–gene pairs with a permutation P value at or below the largest eGene permutation P value were called FDR-significant. At the DE stage, 12,411 genes were tested (59 eGenes), and at the ES stage, 13,176 (126 eGenes). An egNexus or egNexus-lite *cis*-E2G link was counted as overlapping an FDR-significant variant if a variant for the same gene lay within the element.

*Associations at P < 0.05.* For comparisons with the perturbation- and multiome-derived links, variant–gene pairs with both nominal and permutation P < 0.05 were used (665 genes at the DE stage) and overlapped with fine-mapped variants (PIP > 0.2) for 94 UK Biobank traits^63,64^ and with elements linked to the same gene in the CRISPRi screen (**Fig. 6b**). Full evaluation results are listed in **Supplementary Table 9 (DE eQTL)** and **Supplementary Table 10 (ESC eQTL).**

### CRISProg pipeline for mapping regulators of gene programs

Because trans effects of individual CRE perturbations are weak and testing every perturbation against every gene imposes a heavy multiple-testing burden, we developed CRISProg (https://github.com/Deylab999MSKCC/CRISProg) to test perturbations against gene programs, following approaches from *trans*-eQTL mapping^29^. CRISProg (i) defines gene programs, (ii) scores each program in every cell, (iii) tests each perturbation against each program, and (iv) follows up significant regulator–program links at the level of individual genes and pathways. Here, programs were derived from an independent scRNA-seq time course of DE differentiation, and CRE perturbations were aggregated by their screen-identified target genes.

#### Gene program characterization

Co-expression network analysis was performed in R (v4.3.3) with hdWGCNA (v0.3.03), built on WGCNA (v1.72-5), dynamicTreeCut (v1.63-1) and fastcluster (v1.2.6). Genes detected in >=5% of cells were selected for network construction (10,440 genes). Metacells were aggregated within Louvain clusters by k-nearest-neighbour pooling in PCA space (MetacellsByGroups, k = 30, max_shared = 10). Metacell expression was normalized and used as the network input matrix (SetDatExpr, RNA assay, normalized data). The soft-thresholding power was set to the lowest value reaching a signed scale-free topology fit R^2 >= 0.8 (TestSoftPowers, networkType = “signed”), giving a power of 6.

A signed co-expression network was constructed with ConstructNetwork at the selected power using hdWGCNA default parameters (Pearson correlation; signed network and signed topological overlap matrix; deepSplit = 4; PAM stage disabled; minimum module size = 50; dendrogram detection cut height = 0.995; module-merging eigengene dissimilarity threshold = 0.2). Six modules were recovered; 2,993 of the 10,440 genes were assigned to a module and the remaining unassigned (”grey”) genes were discarded.

Module eigengenes were computed as the first principal component of the scaled module expression matrix across all single cells. Functional enrichment of each module gene set was tested against the g:Profiler data sources with gprofiler2^100^ (v0.2.3; gost, organism = “hsapiens”) using the default g:SCS multiple-testing correction (**Supplementary table 11**).

The six hdWGCNA modules served as gene programs. Based on their eigengene dynamics across the DE differentiation time course (**Fig. 7b; Extended Data Fig. 6a,b**) and their enriched pathways, they were annotated as M-1, pluripotency (341); M-2, stress response/early mesendoderm (160); M-3, mesendoderm (61); M-4, definitive endoderm (2,318 genes); M-5, ribosome/translation (58); and M-6, cell cycle (55) (**Supplementary table 12**). M-6 did not change between time points and was not analyzed further.

#### Cell activity scoring based on a gene program

Program activity was scored in each cell of the DE CRE CRISPRi Perturb-seq screen with AUCell (v1.28; R 4.4), using the normalized expression of the 13,821 genes analyzed in the DE CRE CRISPRi Perturb-seq screen. AUCell ranks genes by expression within each cell and calculates the area under the recovery curve of a program’s genes among the top 5% of ranked genes (default setting). Program genes not measured in the screen were removed before scoring, leaving 318 (M-1), 155 (M-2), 57 (M-3), 2,248 (M-4), and 57 (M-5) genes. All subsequent analyses used the 150,641 cells with at least one detected gRNA.

#### Mapping regulators of gene programs

CRE perturbations were aggregated by target gene using the 1,770 significant *cis*-E2G pairs of the screen (1,587 elements, 1,262 genes). A cell was considered perturbed for a gene if it carried at least one gRNA targeting any element paired with that gene. Genes paired with exactly the same elements share the same perturbed cells and were tested once under a combined name, giving 1,199 genes; the 1,195 genes with at least 10 perturbed cells were tested (median 146 perturbed cells; range 12–1,655).

For cell c, gene g and program p, let s_cp be the AUCell score and let x_cg=1 if cell c is perturbed for gene g and x_cg=0 otherwise. For each gene and program, the following model was fitted by ordinary least squares across all n=150,641 cells:

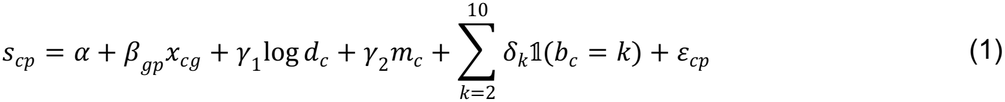

where d_c is the number of genes detected in the cell, which accounts for the dependence of AUCell scores on library complexity; m_c is the number of gRNA-targeted elements in the cell (MOI; mean 9.0); and b_c∈{1,…,10} is the 10 reactions from which the cell was collected. Perturbed cells were thus compared with all other gRNA-carrying cells. The effect size was defined as the estimate of β_gp divided by the residual standard deviation of the model (**Fig. 7c**), and t_gp is the corresponding t statistic.

Significance was assessed by permutation. Cells were stratified by exact MOI, decile of log d_c and reaction. In each of B=10,000 permutations, perturbation indicators were shuffled among cells within each stratum, with the same shuffle applied to all genes so that each cell kept its MOI and covariates, and the model was refitted to give null statistics t_gp^((b)), b=1,…,B. Null statistics were pooled across genes with similar numbers of perturbed cells: for each program, genes were divided into five quantile bins K by perturbed-cell count, and for gene g in bin K

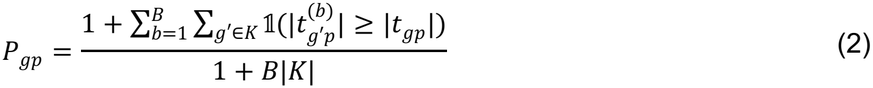

giving a minimum attainable P value of about 4×10^-7^. FDR was controlled with the Benjamini–Hochberg procedure^101^ within each program (1,195 tests per program). Gene–program associations with FDR < 0.05 were considered significant, and the corresponding genes are referred to as regulators of that program (**Supplementary table 13**).

#### Posthoc interpretation of the regulator-program links

To test whether a regulator’s association with a program reflected changes across the program or only in the expression of the regulator itself, equation (1) was refitted for each of the ten regulators with s_cp replaced by the normalized expression of each of the 13,821 genes, using the same perturbed cells and covariates. P values were obtained from the OLS t test, and FDR was controlled across genes separately for each regulator. To check calibration, perturbation indicators were shuffled 20 times within the strata described above and the model was refitted on 2,000 randomly selected genes; 4.4–5.0% of these null tests had P < 0.05 and 0.11–0.20% had P < 0.001.

Genes knocked down in *cis* by a regulator’s own *cis*-elements (the regulator itself, genes tested together with it and genes paired with its elements in the screen) were excluded from all counts and are shown separately (**Extended Data Fig. 6c**). For each M-4 regulator g, the fraction of M-4 genes that changed was compared with the fraction of all genes that changed:

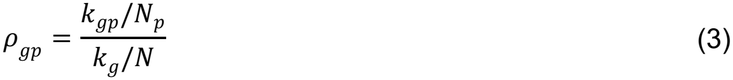

where k_g^(M-4) and k_g are the numbers of M-4 genes and of all genes changed at FDR < 0.05, and N^(M-4) and N are the numbers of M-4 genes and of all genes tested.

Activation of the HRI stress response (**Extended Data Fig. 6f**) was assessed with the genes of the Reactome^102^ pathway “Response of EIF2AK1 (HRI) to heme deficiency” (R-HSA-9648895), the top M-2 pathway in the enrichment analysis (14 of its 15 genes measured). For each M-2 regulator, a one-sided Mann–Whitney U test compared the t statistics of the pathway genes with those of all other genes. Nominal P values are reported for individual genes (**Supplementary table 14**).

Over-representation analysis was performed with ConsensusPathDB^103^ using all pathway databases and Gene Ontology terms (levels 2–5) with default settings. M-2 genes were tested against the 10,440 genes used for network construction (**Extended Data Fig. 6e**), and the M-4 genes changed by each M-4 regulator (FDR < 0.05, excluding *cis*-targets) against the 2,248 measured M-4 genes (**Extended Data Fig. 6d**). Figures show non-redundant pathways and GO biological process terms (level ≥ 3) with q < 0.05 (ConsensusPathDB FDR-adjusted P value), at least three overlapping genes and at most 500 genes, excluding infection- and disease-related terms (**Supplementary table 12** and **Supplementary table 15**). Previous studies linked promoter perturbations to gene programs derived from the perturbation data itself^104,105^, or tested noncoding perturbations against individual genes^106^. CRISProg extends these approaches to development by linking enhancer perturbations, through their target genes, to independently defined developmental programs.

## Statistics & Reproducibility

All data points refer to biological replicates. No statistical method was used to predetermine sample sizes. The investigators were not blinded to allocation during experiments and outcome assessment. No data were excluded unless the differentiation experiment itself failed. The number of biological replicates is reported in the figure legend. Hit element validation RT-qPCR experiments were derived from at least three independent biological experiments. DE enhancer CRISPRi Perturb-seq screen was performed in two batches: 2 lanes and 8 lanes individually. No significant batch effects were found between the batches. hPSC village-eQTL and snMultiome-seq experiments were performed once. All the statistical analysis methods are indicated in the figure legends and Methods. Hit element validation RT-qPCR data are shown as the mean±s.d. Student’s t-test was used for comparison between targeted gRNA and NT gRNA groups. Statistical significance (exact *P*-value) is indicated in each figure.

## Data availability

The parental HUES8 hESC line was obtained from Harvard University under a material transfer agreement. hPSC lines information listed in the **Supplementary Table 8**.

Datasets from this study are available on the IGVF portal (https://data.igvf.org/). IGVF file accession IDs are listed as follow:

Perturb-seq scRNA sequencing: IGVFDS3953JZPW, IGVFDS7695EKYU, IGVFDS5092ZRTP,

IGVFDS2825XVPE, IGVFDS7050SJOO, IGVFDS9657LFIE, IGVFDS5439QRYH,

IGVFDS8011FXHU, IGVFDS8030WTFX, IGVFDS7193LMPH

Perturb-seq gRNA sequencing: IGVFDS3146CXZD, IGVFDS3896SNRQ, IGVFDS3396WXSA,

IGVFDS7840TDNZ, IGVFDS4653ZKWH, IGVFDS3867NHEM, IGVFDS7211UJSF,

IGVFDS0884CWDJ, IGVFDS1008DAXQ, IGVFDS6638WTYM

10x multiome on HUES8 ESC snATAC-seq: IGVFDS3269WTTG

10x multiome on HUES8 ESC snRNA-seq: IGVFDS6468HTJU

10x multiome on HUES8 differentiated into DE snATAC-seq: IGVFDS6093PPKI

10x multiome on HUES8 differentiated into DE snRNA-seq: IGVFDS5241OBAH

village ES scRNA-seq: IGVFDS7469CFGJ

village DE scRNA-seq: IGVFDS1439YEDE

Additional sequencing data inputs are available at GEO, accession no. GSE213394 (published DE RNA-seq, scRNA-seq, ATAC-seq, ChIP-seq, Hi-C data), GSE63525 (published K562 Hi-C data) and GSE72816, GSE177081, GSE177471 (published ChIA-PET data). K562 analyses used the ENCODE CRISPR enhancer–gene benchmark^21^, K562 ISSAAC-seq multiome data^60^ and published scE2G K562 predictions^47^.

## Code availability

Publicly available software and packages were used throughout this study in accordance with each developer’s instructions.

egNexus is available at https://github.com/Deylab999MSKCC/egnexus

Variant calling and filtering is available at https://github.com/huangfulab/WGS-variant-calling-elprep. It was adapted from Shea Lambert’s MSKCC Variant Calling workflow (https://github.com/SheaML/MSKCC_Variant_Calling).

CRISProg is available at https://github.com/Deylab999MSKCC/CRISProg; web interface: https://deylab999mskcc.github.io/CRISProg-web/

## Notes

### Competing Interest Statement

The authors have declared no competing interest.

